# NAD+ dependent deacetylase SIRT7 mediates vitamin D signaling to protect pancreatic β cells

**DOI:** 10.64898/2026.12.05.771577

**Authors:** Jie Wu, Liu Wang, Xiaoqiang Sun, SM Bukola Obayomi, Zhuqing Li, Chunbo Ai, Thanh Nguyen, Gavin Peirce, Aleksey V. Matveyenko, Zong Wei

## Abstract

β cell dysfunction is the driving force of type 2 diabetes mellitus (T2DM) pathogenesis^1–4^. Vitamin D regulates insulin secretion and stress responses in β cells at the transcription and epigenetic levels^5^. However, the functional epigenetic modulators for its downstream action in pancreatic β cells remain largely unexplored. Here we demonstrate that Sirtuin 7 (SIRT7), a nicotinamide adenine dinucleotide (NAD+)-dependent lysine deacetylase, is a key epigenetic cofactor of vitamin D receptor (VDR) that integrates vitamin D and NAD+ signaling to promote physiological function and suppress maladaptive responses in β cells. β cell-specific loss of Sirtuin 7 (Sirt7βKO) leads to decreased insulin secretion and impaired glucose tolerance in female and male lean mice. Metabolic or inflammatory stress significantly exacerbates glucose intolerance and β cell dysfunction in Sirt7βKO mice. The impairment of insulin secretion in female Sirt7βKO mice are more pronounced than that in male Sirt7βKO mice. Transcriptional profiling revealed that loss of SIRT7 reduces the expression of a large cohort of β cell function and lineage genes, while enhancing the expression of inflammatory pathways, metabolic stress-induced responses, and β cell death markers. SIRT7 interacts with VDR and is required for vitamin D-dependent gene expression in islets. Importantly, SIRT7 is required for vitamin D’s action in promoting insulin secretion and protecting against β cell dysfunction *in vivo*. Loss of SIRT7 diminished chromatin accessibility at cis-regulatory elements (CREs) of genes regulating insulin secretion and β cell function. In addition, SIRT7 deacetylates H3K18ac at CREs of proinflammatory genes. Lastly, intracellular NAD+ levels are critical for β cell function, and we found that pharmacological NAD+ elevation reduces β cell dysfunction partially through SIRT7. The NAD+-SIRT7 beneficial effect in islets can be further synergized by vitamin D. Collectively, these data reveal the VDR-SIRT7 as an epigenetic convergence point of vitamin D and NAD+ signaling that protects β cells from metabolic and inflammatory stress.

## Introduction

The pathogenesis of type 2 diabetes (T2D) involves β cell dysfunction and eventual loss of β cell mass^1–4^. In T2D, β cell dysfunction is manifested by impaired insulin secretion and reduced β cell mass, which leads to a hyperglycemic diabetic state^4,6,7^. Although therapeutic approaches are available for T2D, preservation of β cell function and mass under chronic stress remains challenging^8,9^.

Vitamin D has multifaceted roles in glucose metabolism through distinct mechanisms in adipose^10^, liver^11,12^, immune system^13^ and pancreatic islets^14^. Vitamin D deficiency in rats leads to reduced serum insulin and impaired islet insulin secretion^15–17^. In vitamin D-deficient mice, vitamin D supplementation restores insulin secretion capacity^18–21^. Multiple human studies have revealed strong correlation between insufficient vitamin D level and increased diabetes incidence and reduced islet function^22–25^. Importantly, multiple clinical studies and meta-analysis have shown that supplementation of vitamin D in vitamin D-deficient subjects can reduce incidence of both T2D and type 1 diabetes (T1D) and increase the reversion of prediabetes to normoglycemia in general population^25–29^.

Several studies have shown that vitamin D or over-expression of VDR repressed cytokine-induced inflammation and apoptosis in β cells ^5,14,21,30,31^. Vitamin D also reduces ER stress in islets by suppressing expression of PERK, CHOP and other unfolded protein response (UPR) modulators^21,32^. Our recent work revealed that vitamin D induces a switch of the balance between vitamin D receptor (VDR) and its two antagonistic chromatin remodelers, BRD9-ncBAF and BRD7-PBAF, to activate anti-inflammatory responses in β cells and protection against β cell dysfunction in several T2D mouse models^21^. In addition to chromatin accessibility, multiple histone modifications also play essential and distinct roles in the β cell stress response^21^. How VDR directly or indirectly reshapes the chromatin landscape in stressed β cells, however, remains largely unknown.

Intracellular NAD+ is essential for islet function, whereas boosting NAD+ level in dysfunctional islets improves islet function and glucose homeostasis^33–35^. Besides its indispensable role in regulating cellular energy metabolism, NAD+ fluctuation could also directly shape gene expression by limiting the activity of NAD+ consuming enzymes such as PARP and sirtuins^36^. SIRT7, a member of Sirtuins family, is a nicotinamide adenine dinucleotide (NAD+)-dependent deacetylases localized largely in the nucleus^37,38^. Distinct from other nuclear-localized sirtuins, histone substrates of SIRT7 are more restricted and only limited to acetylated histone H3 lysine 18^39^and 36^40^, suggesting unique mechanisms in regulating gene expression^41^. In addition to its function in oncogenesis and aging^42^, SIRT7 has been shown to be a key modulator of insulin resistance by regulating adipogenesis and gluconeogenesis in liver^39,43–45^. In contrast, despite its abundance in pancreatic islets, the potential function of SIRT7 in pancreatic islets and insulin secretion remains unexplored.

Here, we identified SIRT7 as an essential epigenetic regulator to integrate vitamin D and NAD+ signaling in β cells. Through genetic, physiological, pharmacological and proteomics approaches, we demonstrated that β cell specific SIRT7 is required for insulin secretion and glucose homeostasis in both lean and obese mice by promoting the expression of β cell functional genes and suppressing proinflammatory genes. SIRT7 interacts with VDR and is required for the transcriptional, cellular, and physiological effects of vitamin D in dysfunctional β cells. Mechanistically, SIRT7 deacetylates H3K18ac, a modification elevated in inflammation and repressed by VDR. Replenishing the depleted NAD+ pool in stressed islets enhances insulin secretion and can be further strengthened by vitamin D. These beneficial effects are largely due to β cell specific expression of SIRT7. In brief, our findings define SIRT7 as an essential epigenetic hub sensing both vitamin D and NAD+ signaling to preserve β cell function.

## Results

### Loss of SIRT7 in β cells resulted in impaired insulin production and secretion

SIRT7 has been reported to predominantly localize and function in nucleus^37^. We confirmed the expression and localization of SIRT7 by immunofluorescence staining in β cells (**Fig. 1A**). To investigate the β cell-specific function, we generated pancreatic β cell-specific *Sirt7* knockout mice (Sirt7^F/F^; Rip-cre, hereinafter referred as **Sirt7βKO**) by crossing B6.Cg-Tg(Ins2-cre)25Mgn/J (hereinafter referred as **Rip-cre**) with B6.129S(SJL)-Sirt7tm1.1Auw/J (hereinafter referred as **Sirt7^F/F^**) mice. The efficiency of *Sirt7* ablation in isolated islets was confirmed via qPCR targeting exon 6 to exon 9 of *Sirt7*, located between loxP sites (**Fig. S1A**). 8-week-old Sirt7βKO mice exhibited similar body weight compared to Sirt7^F/F^ and Rip-cre (**Fig. S1B**). Both lean and high fat diet (HFD)-fed Sirt7βKO mice showed elevated fasting glucose compared to either Sirt7^F/F^ or Rip-cre mice (**Fig. 1C**). No significant differences in body weight gain were observed among HFD-fed Sirt7^F/F^, Rip-cre, and Sirt7βKO mice (**Fig. S1B-C**). To assess glucose tolerance, we performed intraperitoneal (I.P.) glucose tolerance test (IPGTT). 8-week-old lean female Sirt7βKO mice showed significant decreased glucose tolerance (**Fig. 1D-E**) and impaired insulin secretion (**Fig. 1F**). Similarly, male Sirt7βKO also exhibited reduced glucose tolerance and insulin secretion (**Fig. 1G-I**). Importantly, 16 weeks of HFD dramatically exacerbated the defects in glucose tolerance and insulin resistance in Sirt7βKO female mice compared to either Sirt7^F/F^ or Rip-cre controls (**Fig. 1J-L**). Male Sirt7βKO under HFD also showed similar defects in glucose tolerance between Sirt7βKO and controls (**Fig. 1M-N**), although the difference in insulin secretion is less pronounced (**Fig. 1O**). We didn’t observe significant difference in β cell mass between Sirt7^F/F^ and Sirt7βKO mice after 16 weeks of HFD (**Fig. S1D**). Compared to Sirt7^F/F^ control, Sirt7βKO mice showed similar pancreatic insulin content (**Fig. S1E**). The insulin content in isolated islets, however, showed a small but significant reduction in female Sirt7βKO mice (**Fig. 1P**). This deficit was accompanied by elevated *ad libitum* blood glucose and a concomitant reduction in serum insulin (**Fig. S1F**). In addition, Sirt7βKO mice displayed a reduced first-phase insulin secretion *in vivo* (**Fig. 1Q**). Altogether, these findings indicate that depletion of Sirt7 in β cells impairs insulin production and secretion in both female and male lean mice, while metabolic stress exacerbated the defects in islet function.

**Figure 1.**
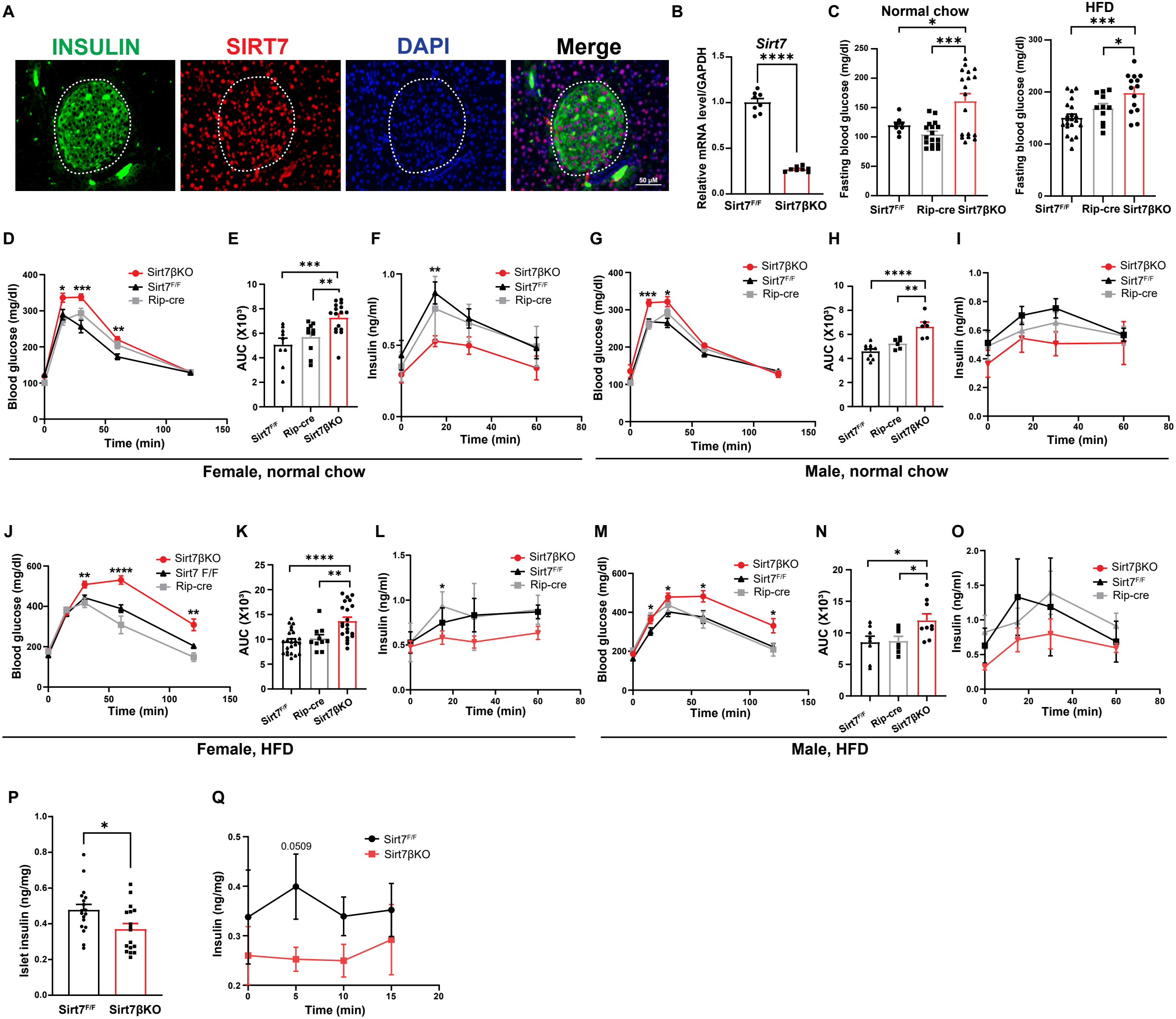
Loss of SIRT7 reduces insulin production and secretion *in vivo.* A. Representative images of immunofluorescence staining of INSULIN (green), SIRT7 (red), and DAPI (blue) in mouse pancreas section showing localization of nuclear SIRT7 in mouse β cells. Scale bar, 50 µm. B. qPCR targeting the deleted exon of *Sirt7* in Sirt7 F/F and Sirt7βKO islets showing the knockout efficiency (Sirt7^F/F^ mice, n = 8; Sirt7βKO mice, n = 8). p = 4.22459E-11. C. Fasting glucose in female Sirt7^F/F^ and Sirt7βKO mice fed with normal chow at 8 weeks of age (left) (Sirt7^F/F^ mice, n = 8; Rip-cre mice, n = 17; Sirt7βKO mice, n = 18) or HFD for 16 weeks (right) (Sirt7^F/F^ mice, n = 21; Rip-cre mice, n = 11; Sirt7βKO mice, n = 14). p (Sirt7βKO vs Rip-cre) = 0.00031; p (Sirt7βKO vs Sirt7^F/F^) = 0.0462; p (HFD Sirt7βKO vs HFD Rip-cre) = 0.0424; p (HFD Sirt7βKO vs HFD Sirt7^F/F^) = 0.00031. D. IPGTT of lean female Sirt7^F/F^ and Sirt7βKO mice (Sirt7^F/F^ mice, n = 9; Rip-cre mice, n = 10; Sirt7βKO mice, n = 16). p (Sirt7βKO vs Sirt7^F/F^, 15min) = 0.0277; p (Sirt7βKO vs Sirt7^F/F^, 30min) = 0.0001; p (Sirt7βKO vs Sirt7^F/F^, 60min) = 0.0014. E. AUC from (D) (Sirt7^F/F^ mice, n = 9; Rip-cre mice, n = 10; Sirt7βKO mice, n = 16). p (Sirt7βKO vs Rip-cre) = 0.0049; p (Sirt7βKO vs Sirt7^F/F^) = 0.0009. F. *In vivo* GSIS of lean female Sirt7^F/F^ and Sirt7βKO mice at 8 weeks of age (0-60min) (Sirt7^F/F^ mice, n = 6; Rip-cre mice, n = 6; Sirt7βKO mice, n = 7). p (Sirt7βKO vs Sirt7^F/F^, 15min) = 0.0017. G. IPGTT of lean male Sirt7 F/F and Sirt7βKO mice (Sirt7^F/F^ mice, n = 10; Rip-cre mice, n = 6; Sirt7βKO mice, n = 6). p (Sirt7βKO vs Sirt7^F/F^, 15min) = 0.0006; p (Sirt7βKO vs Sirt7^F/F^, 30min) = 0.0105. H. AUC from (G) (Sirt7^F/F^ mice, n = 10; Rip-cre mice, n = 6; Sirt7βKO mice, n = 6). p (Sirt7βKO vs Rip-cre) = 0.0070; p (Sirt7βKO vs Sirt7^F/F^) = 9.53792E-05. I. *In vivo* GSIS of lean male Sirt7 F/F and Sirt7βKO mice (0-60min) (Sirt7^F/F^ mice, n = 18; Rip-cre mice, n = 7; Sirt7βKO mice, n = 3). J. IPGTT of female Sirt7 F/F and Sirt7βKO mice fed with HFD for 16 weeks (Sirt7^F/F^ mice, n = 23; Rip-cre mice, n = 10; Sirt7βKO mice, n = 21). p (Sirt7βKO vs Sirt7^F/F^, 30min) = 0.0033; p (Sirt7βKO vs Sirt7^F/F^, 60min) = 9.58642E-06; p (Sirt7βKO vs Sirt7^F/F^, 120min) = 0.0011. K. AUC from (J) (Sirt7^F/F^ mice, n = 23; Rip-cre mice, n = 10; Sirt7βKO mice, n = 21). p (Sirt7βKO vs Rip-cre) = 0.0078; p (Sirt7βKO vs Sirt7^F/F^) = 3.93183E-05. L. *In vivo* GSIS of female Sirt7 F/F and Sirt7βKO mice fed with HFD for 16 weeks 0-60min) (Sirt7^F/F^ mice, n = 4; Rip-cre mice, n = 4; Sirt7βKO mice, n = 8). p (Sirt7βKO vs Rip-cre) = 0.0456. M. IPGTT of male Sirt7 F/F and Sirt7βKO mice fed with HFD for 16 weeks (Sirt7^F/F^ mice, n = 8; Rip-cre mice, n = 7; Sirt7βKO mice, n = 9). p (Sirt7βKO vs Sirt7^F/F^, 15min) = 0.0466; p (Sirt7βKO vs Sirt7^F/F^, 30min) = 0.0327; p (Sirt7βKO vs Sirt7^F/F^, 60min) = 0.0269; p (Sirt7βKO vs Sirt7^F/F^, 120min) = 0.0218. N. AUC from (M) (Sirt7^F/F^ mice, n = 8; Rip-cre mice, n = 7; Sirt7βKO mice, n = 9). p (Sirt7βKO vs Rip-cre) = 0.0287; p (Sirt7βKO vs Sirt7^F/F^) = 0.0269. O. *In vivo* GSIS of male Sirt7^F/F^ and Sirt7βKO mice fed with HFD for 16 weeks (0-60min) (Sirt7^F/F^ mice, n = 3; Rip-cre mice, n = 5; Sirt7βKO mice, n = 5). P. Insulin content in isolated islets from lean female Sirt7^F/F^ or Sirt7βKO mice (Sirt7^F/F^ mice, n = 18; Sirt7βKO mice, n = 17). p = 0.0193. Q. *In vivo* GSIS in lean female Sirt7^F/F^ and Sirt7βKO mice measured during the first phase (0-15min) of insulin secretion (Sirt7^F/F^ mice, n = 5; Sirt7βKO mice, n = 6). All data are represented as mean ± SEM, with statistical analysis performed by Student’s two-tailed t-test (B, P), one-way ANOVA (C, E, H, K, N), or two-way ANOVA (D, F, G, I, J, L, M, O, Q) (****p < 0.0001, ***p < 0.001, **p < 0.01, *p < 0.05).

### SIRT7 orchestrates the transcriptional program required for β cell identity and secretory function

To further investigate the molecular function of SIRT7 in islets, we transduced isolated islets from Sirt7^F/F^ mice with either an adenoviral vector carrying Cre-EGFP (hereinafter referred as **Sirt7adKO**), or a control adenovirus expressing EGFP (hereinafter referred as **Sirt7adCtrl**) to determine the cellular and gene expression changes upon transient loss of SIRT7 in islets (**Fig. S2A**). Transmission electron microscopy (TEM) showed that the density of matured insulin granules is reduced in Sirt7adKO islets (**Fig. 2A-B**). Through RNA-seq, we identified 1,149 genes repressed and 724 genes activated by SIRT7 in islets (**Fig. 2C**). SIRT7-activated genes are enriched in the categories of insulin secretion, glucose homeostasis, and G protein-coupled receptor signaling pathway (**Fig. 2D**, top). SIRT7-repressed genes are highly related to regulation of programmed cell death and apoptotic signaling pathway (**Fig. 2D**, bottom). Importantly, expression of insulin secretion-related functional genes (*Ins1, Glp1r, Vamp2)* and β cell identity genes (*Nkx6-1, Pdx1)* were downregulated in SIRT7adKO islets (**Fig. 2E**). Importantly, SIRT7 deficiency led to the simultaneous downregulation of multiple critical nodes within the insulin secretory machinery (**Fig. 2F**), including genes essential for glucose stimulated insulin secretion (*Abcc8/SUR1, Cacna1c, Cacna1d, Vamp2*), GLP-1 downstream signaling (*Glp1r, Ragef4, Pclo, and Rab3a*), and fatty acids downstream signaling (*Ffar1, Gnaq, Plcp1*). In contrast, multiple genes in cell death pathway (*Bad, Bax, Casp6, Casp8)*, were highly elevated in SIRT7adKO islets (**Fig. 2E**). Functionally, Sirt7adKO islets showed significantly reduced insulin secretion (**Fig. S2B**). To explore the sex-dependent dimorphism, we performed RNA-seq on isolated islets from female or male Sirt7^F/F^ and Sirt7βKO mice. While loss of SIRT7 induced similar changes of gene expression related to insulin secretion pathways in both male and female, a number of genes are differentially regulated by SIRT7 in male and female islets (**Fig. 2G**). Interestingly, a cohort of genes are repressed only in islets from female Sirt7βKO mice (**Fig. 2G**). GO analysis showed enrichment in mitochondrial function pathway, including respiratory electron transport, TOR signaling, and complex IV assembly (**Fig. 2G**). To further verify that these gene changes are due to β cell-specific SIRT7, we isolated islets from Sirt7^F/F^ and Sirt7βKO mice (**Fig. 2H**, top) and performed qPCR to determine gene expression changes with β cell specific loss of SIRT7. Indeed, the expression of multiple insulin secretion-related genes (*Ins1, Nkx 6-1, Pdx1, Il1r1, Tgfbr1, Nr1d1, Atp2a2, Itpr1, Glp1r*) were decreased in isolated islets from Sirt7βKO mice (**Fig. 2I**). *Ex vivo* glucose stimulated insulin secretion also confirmed that Sirt7βKO islets showed reduced insulin secretion in both 3mM and 20mM glucose (**Fig. 2J**).

**Figure 2.**
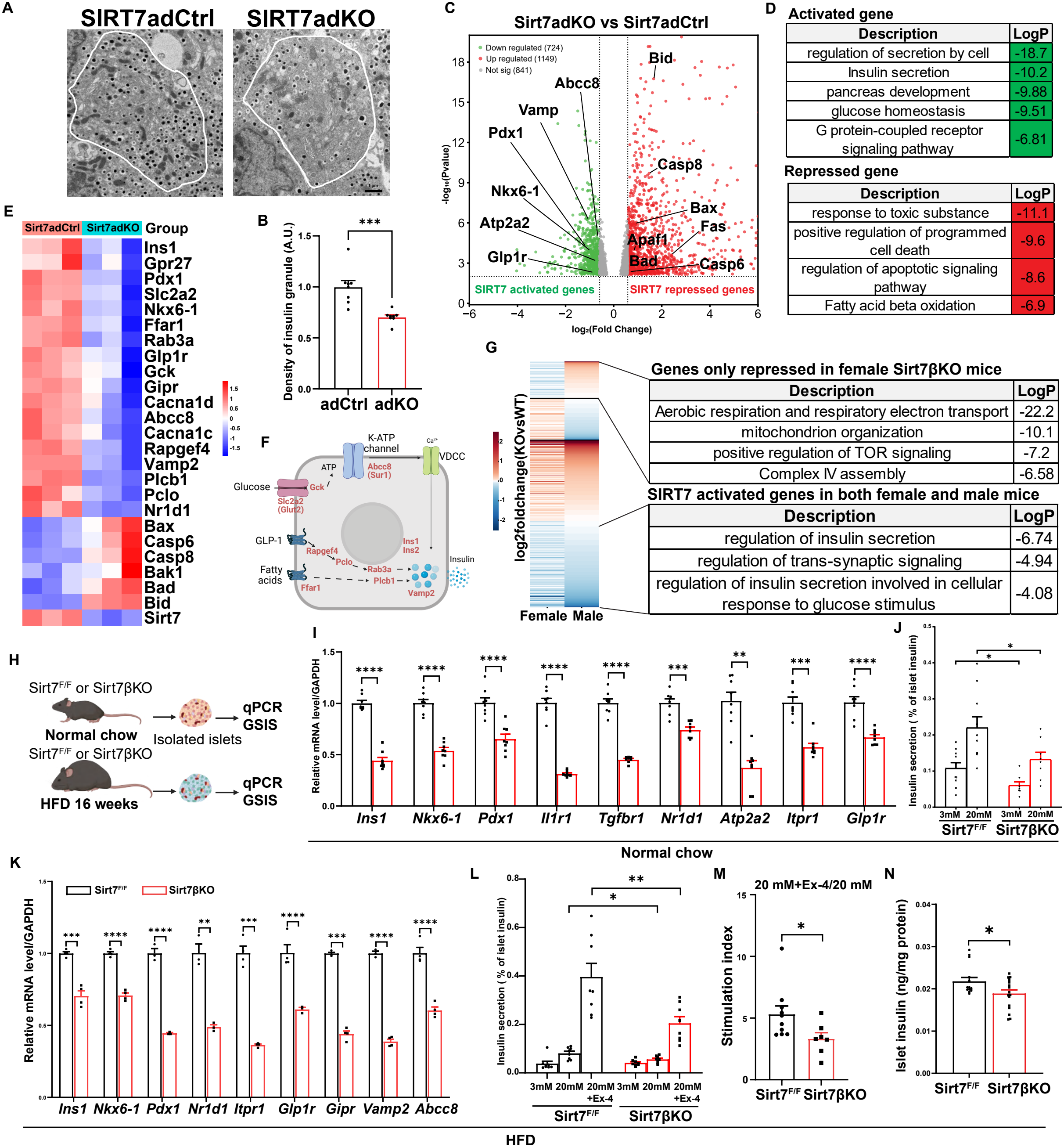
SIRT7 is essential for β cell insulin secretion and survival. A. Transmission electron microscopy (TEM) of insulin granules in SIRT7adCtrl and SIRT7adKO islets. Scale bar, 1µm. B. Density of insulin granules from (A). Quantifications are shown by insulin granule (black) area/whole islet (outlined in white) area (n = 8 samples/group). p = 0.0006. C. Volcano plot for differentially expressed genes (DEGs) in SIRT7adCtrl and SIRT7adKO islets: green color highlights down-regulated genes in SIRT7adCtrl/SIRT7adKO, red color highlights up-regulated genes in SIRT7adCtrl/SIRT7adKO (*P*_adj_ < 0.05, and |log_2_[fold change]| ≥ 0.5), and grey color displays non-significant genes. D. Enriched gene ontology (GO) terms of Sirt7-activated (top, red) and -repressed genes (bottom, green). E. Heatmap of expression level of representative genes from (C) involved in islet function and stress responses. F. Schematic of insulin secretion pathway in β cells. The SIRT7-dependent genes discovered in (C) are labelled with red. Created in BioRender. Wu, J. (2026) https://BioRender.com/fybc0vf. G. Heatmap(left) and GO analysis (right) of DEGs in islets from female or male Sirt7F/F and Sirt7βKO mice. H. Schematic of experiment design in G-L: islets were isolated from lean female Sirt7^F/F^ and Sirt7βKO mice at 8 weeks of age, or female Sirt7^F/F^ and Sirt7βKO mice fed with HFD for 16 weeks from 8 weeks of age for qPCR and GSIS. Created in BioRender. Wu, J. (2026) https://BioRender.com/fybc0vf. I. qPCR showing expression of SIRT7-dependent genes in islets from lean female Sirt7^F/F^ and Sirt7βKO mice at 8 weeks of age (n = 8 biological replicates/group). p_Ins1_ = 7.52418E-10, p_Nkx6-1_ = 6.99915E-06, p_Pdx1_ = 0.0009, p_Il1r1_ = 1.63645E-09, p_Tgfbr1_ = 4.02842E-09, p_Nr1d1_ = 0.0004, p_Atp2a2_ = 0.0098, p_Itpr1_ = 0.0002, p_Glp1r_ = 3.01055E-05. J. *Ex vivo* GSIS at 3 mM, 20 mM glucose of isolated islets from lean female Sirt7^F/F^ and Sirt7βKO mice at 8 weeks of age (Sirt7^F/F^ islet, n = 10 biological replicates/group; Sirt7βKO islets, n = 8 biological replicates/group). p_3mM_ = 0.0278, p_20mM_ = 0.0358. K. qPCR showing expression of SIRT7-dependent genes in islets from female Sirt7^F/F^ and Sirt7βKO mice fed with HFD (Sirt7^F/F^: n_Nr1d1_ = 3 biological replicates/group, n_Vamp2_ = 3 biological replicates/group; Sirt7βKO: n_Nr1d1_ = 3 biological replicates/group, n_Glp1r_ = 3 biological replicates/group; other genes: n = 4 biological replicates/group). p_Nr1d1_ = 0.0005, p_Itpr1_ = 1.06574E-06, p_Glp1r_ = 1.30566E-05, p_Gipr_ = 2.79276E-06, p_Vamp2_ = 9.35499E-06, p_Abcc8_ = 9.62161E-05. L. *Ex vivo* GSIS at 3 mM, 20 mM glucose and 20 mM glucose+Exendin-4 of isolated islets from female Sirt7^F/F^ and Sirt7βKO mice fed with HFD (Sirt7^F/F^ islet, n = 8 biological replicates/group; Sirt7βKO islets, n = 8 biological replicates/group). p_20mM_ = 0.0267, p_20mM+Ex4_ = 0.0090. M. Stimulation index (20 mM glucose+Exendin-4/20 mM glucose) from (L) (HFD Sirt7^F/F^: n = 9 biological replicates, HFD Sirt7βKO: n = 7 biological replicates). p = 0.0433. N. Insulin content in isolated islets from female Sirt7^F/F^ and Sirt7βKO mice fed with HFD (Sirt7^F/F^ islet, n = 15 biological replicates/group; Sirt7βKO islets, n = 17 biological replicates/group). p = 0.0287. All data are represented as mean ± SEM, with statistical analysis performed by DESeq2 (two-sided test) with Benjamini-Hochberg adjustment for multiple testing (FDR < 0.05) (C-E, G), Student’s two-tailed t-test (B, I, K, N), or one-way ANOVA (J,L,M) (****p < 0.0001, ***p < 0.001, **p < 0.01, *p < 0.05).

To further determine the function of SIRT7 in islets under metabolic stress such as high fat diet (HFD), we isolated islets from Sirt7βKO and Sirt7^F/F^ mice under HFD (**Fig. 2H**, bottom). qPCR showed reduction of key β cell genes (*Ins1, Nkx6-1, Pdx1, Nr1d1, Itpr1, Glp1r, Gipr, Vamp2, Abcc8*) in Sirt7βKO islets (**Fig. 2K**). Since the expression of *Glp1r* and some downstream effectors are reduced in both Sirt7adKO and Sirt7βKO islets (**Fig. 2C, 2E, 2F, 2I**), we determined whether the GLP-1 incretin effect depends on SIRT7. We first tested Exendin-4^46^ (Ex-4, a GLP-1R agonist) on Sirt7KO INS1 cells and found the insulin stimulation index were reduced (**Fig. S2C**). Next, we performed glucose stimulated insulin secretion (GSIS) in isolated islets from Sirt7^F/F^ and Sirt7βKO mice fed with HFD and found that insulin secretion under 20 mM glucose or 20mM glucose+Ex-4 were significantly reduced in Sirt7βKO islets(**Fig. 2L-M**). We also observed a small but significant reduction in islet insulin content (**Fig. 2N**) in HFD Sirt7βKO islets, consistent with what we observed in lean mice (**Fig. 1Q**). Taken together, our data suggests that SIRT7 directly regulates numerous key β cell function and stress response genes, and maintains β cell secretory capacity and incretin responses in both homeostatic and metabolic stressed conditions.

### SIRT7 is required for vitamin D function in rescuing β cell dysfunction in diabetic female mice

We and others previously demonstrated that vitamin D receptor (VDR) is a key modulator of β cell function and survival^16,21,47,48^. To identify putative VDR co-factors in β cells, we reanalyzed our previous proteomic datasets of INS1 cells expressing HA-tagged VDR^21^. In addition to known cofactors such as HDAC1-3, we found that SIRT7 is strongly associated with VDR in a ligand-dependent fashion (**Fig. 3A**), which is further confirmed by co-immunoprecipitation (Co-IP) in a different INS1 cell line expressing V5 tagged-SIRT7 (**Fig. 3B**). In addition, we also performed immunoprecipitation (IP) for V5-tagged SIRT7 followed by mass spectrometry and identified 529 SIRT7-interacted proteins that are highly relevant to chromatin modification, inflammation pathway and apoptotic process (**Fig S3A**). A significant portion of VDR and SIRT7 interactomes are overlapped (175) (**Fig. 3C**) and enriched in the biological process related to epigenetic regulation, gene expression, chromosome organization, and apoptosis (**Fig. 3D**), further suggesting VDR and SIRT7 cooperate on chromatin to mediate downstream epigenetic changes and transcription. To determine whether SIRT7 is required for VDR agonist (calcipotriol) action, we activated VDR in Sirt7adKO and Sirt7adCtrl islets (**Fig. 3E**) and performed RNA-seq. Importantly, we found a majority of vitamin D-activated genes (1,406 out of 2,485) in Sirt7adCtrl islets can no longer be activated by vitamin D in Sirt7adKO islets (**Fig. 3F**). These genes are enriched in Golgi vesicle-mediated transport (**Fig. 3G**), suggesting a link to insulin secretion. Therefore, we hypothesized that SIRT7 is required for vitamin D mediated gene activation in healthy islets.

**Figure 3.**
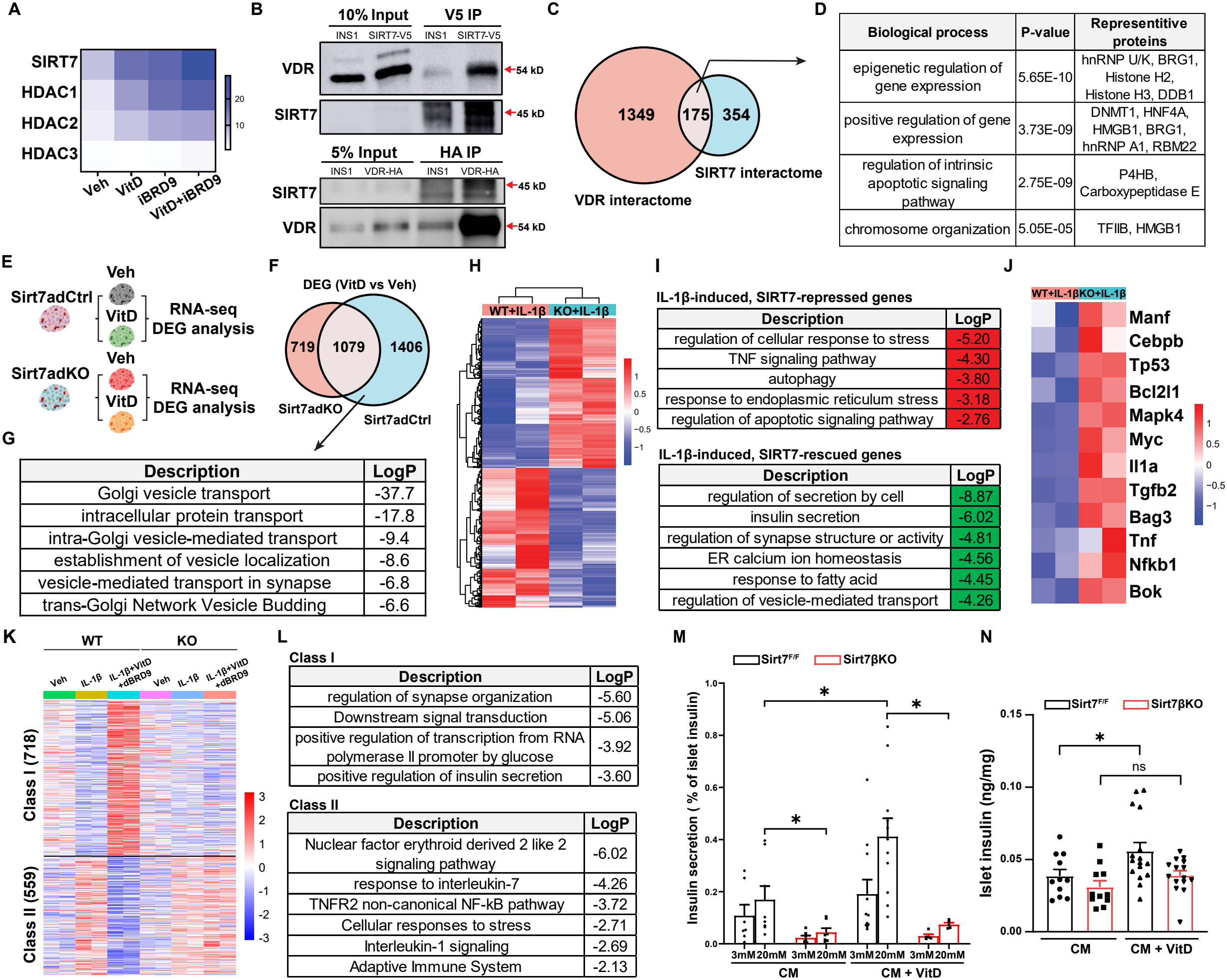
SIRT7 is required for vitamin D-dependent gene regulation in healthy and dysfunctional β cells. A. Heatmap of peptide counts of VDR-interacting mass spectrometry in INS1 cell treated with vehicle, vitamin D, iBDR9, vitamin D+iBRD9. B. Western blot of SIRT7/VDR in immunoprecipitates (IP) of endogenous VDR/SIRT7 from INS1 cells. C. Venn diagram showing overlapping proteins between SIRT7 interactome and VDR interactome. D. Enriched GO terms of the overlapping proteins between VDR and SIRT7 interactome and representative proteins. E. Schematic of experiment design for identifying SIRT7-dependent vitamin D-activated genes in islets. F. Venn diagram showing the overlap of vitamin D activating genes in SIRT7adCtrl and SIRT7adKO islets. G. Enriched GO terms of SIRT7-dependent, vitamin D-activated genes defined in (F). H. Heatmap of DEGs in IL-1β-treated Sirt7WT and Sirt7KO INS1 cells I. Enriched gene ontology terms of IL-1β-induced SIRT7-repressed (top, red) or -rescued (bottom, green) genes. J. Heatmap of selected SIRT7-repressed proinflammatory and stress genes from (I). K. Heatmap of vitamin D-induced, IL-1β induced/repressed genes in IL-1β-stressed Sirt7WT and Sirt7KO INS1 cells. L. Selected enriched gene ontology categories for class I and class II genes in (K). M. *Ex vivo* GSIS of isolated islets from lean Sirt7^F/F^ or Sirt7βKO mice treated with CM or CM+vitamin D (Sirt7^F/F^ CM islet: n = 7 biological replicates, Sirt7βKO CM islet: n = 7 biological replicates, Sirt7^F/F^ CM+vitamin D islet: n = 11 biological replicates, Sirt7βKO CM+vitamin D islet: n = 5 biological replicates). p_20mM_ (Sirt7βKO CM vs Sirt7F/F CM) = 0.0477, p_20mM_ (Sirt7F/F CM vs Sirt7F/F CM+vitamin D) = 0.0192, p_20mM_ (Sirt7βKO CM+vitamin D vs Sirt7F/F CM+vitamin D) = 0.0189. N. Islet insulin content in cytokine mix (CM) or CM+vitamin D-treated Sirt7 F/F or Sirt7βKO islets (Sirt7F/F CM: n = 11 biological replicates, Sirt7βKO CM: n = 11 biological replicates, Sirt7F/F CM+vitamin D: n = 16 biological replicates, Sirt7βKO CM+vitamin D: n = 15 biological replicates). p (Sirt7F/F CM+vitamin D vs Sirt7F/F CM) = 0.0412. All data are represented as mean ± SEM, with statistical analysis performed by DESeq2 (two-sided test) with Benjamini-Hochberg adjustment for multiple testing (FDR < 0.05) (F-L), or one-way ANOVA (M,N) (**p < 0.01, *p < 0.05). Differential protein abundance was determined using appropriate statistical tests as described in the Methods, with *p* values adjusted for multiple testing using the Benjamini-Hochberg method (C-D).

Since vitamin D is known to suppress inflammatory response in a variety of cell types including β cells^13^, we tested whether SIRT7 is required for vitamin D-mediated anti-inflammatory transcriptional responses in β cells. When exposed to IL-1β, Sirt7KO INS1 cells showed elevated expression of genes related to inflammatory responses, ER stress responses, and cell death, and reduced expression of genes related to β cell function such as insulin secretion and vesicle-mediated transport (**Fig. 3H**-**J****, Fig. S3B**). Vitamin D is known to suppress IL-1β induced transcriptional responses in β cells. To identify whether those transcriptional changes depend on SIRT7, we compared transcriptional responses to vitamin D in Sirt7WT and Sirt7KO INS1 cells challenged with IL-1β. We found 718 genes (Class I) were repressed by IL-1β and derepressed by vitamin D in Sirt7WT cells, but not in Sirt7KO cells (**Fig. 3K**). These genes are enriched in insulin secretion function (**Fig. 3L**, top). On the other hand, 559 genes (Class II) were induced by IL-1β and further repressed by vitamin D in Sirt7WT cells, but not in Sirt7KO cells (**Fig. 3K**). These genes were related to TNF and inflammatory pathways (**Fig. 3L**, bottom), indicating that the anti-inflammatory effect of vitamin D is also required SIRT7. To further validate the role of SIRT7 in vitamin D-mediated islet protection, we exposed Sirt7^F/F^ or Sirt7βKO islets to cytokine mix (IL-1β+TNF-α+IFN-γ, hereinafter referred as **CM**) in the presence or absence of vitamin D. We observed impaired basal and high glucose-stimulated insulin secretion in CM-stressed islets, which were rescued by vitamin D in Sirt7^F/F^ islets (**Fig. 3M**). Importantly, this protected effect of vitamin D was lost in Sirt7βKO islets (**Fig. 3M**). Similarly, vitamin D increased islet insulin content in cytokine-stressed Sirt7^F/F^ islets but failed to do so in Sirt7βKO (**Fig. 3N**) or Sirt7adKO islets (**Fig. S3C**). Altogether, these results indicate that protective effect of vitamin D in inflammatory islets is contingent on SIRT7 activity.

### Vitamin D protects β cells against HFD-induced metabolic stress through SIRT7 in female mice

Overnutrition, such as HFD, imposes severe metabolic stress on pancreatic islets, leading to glucolipotoxicity, oxidative stress, and eventual β cell exhaustion^49^. Consistent with our observation of the metabolic defect of Sirt7βKO mice under HFD, we found that Sirt7adKO islets are more susceptible to glucolipotoxicity *in vitro*, showing reduced expression of multiple genes in the insulin secretion pathways and induced expression of inflammation-related genes (**Fig. S4A-B**). We then tested whether SIRT7 is required for vitamin D’s action on metabolic stressed dysfunction islets. We challenged Sirt7^F/F^ and Sirt7βKO mice with HFD for 16 weeks, isolated islets for transient *ex vivo* vitamin D treatment, and assessed transcriptional and functional change (**Fig. 4A**). RNA-seq analysis revealed that SIRT7-activated genes in islets from HFD mice are predominantly associated with insulin secretion and fatty acid homeostasis such as *Gipr*, *Glp1r*, *Ffar1*, and *Abcc8* (**Fig. 4B-C**). In contrast, SIRT7-repressed genes are enriched in inflammatory and stress response such as *Jun*, *Irf9*, *Cxcl10*, etc. (**Fig. 4B-C**). Importantly, vitamin D activates or represses significantly less genes in islets from Sirt7βKO HFD mice. By comparing DEGs between Sirt7^F/F^ and Sirt7βKO HFD islets, we identified that SIRT7-dependent, vitamin D-upregulated genes are related to insulin secretion and cell cycle (**Fig. 4D-E**). Sirt7-dependent, vitamin D-downregulated genes are highly relevant to inflammation and programmed cell death (**Fig. 4F-G**). qPCR confirmed that candidate genes in both groups (vitamin D-activated genes: *Glp1r*, *Gipr*, and *Nr1d1, vitamin D-repressed genes: Irf4* and *P2rx7*). (**Fig. 4H**). Functionally, vitamin D significantly sensitized islets from HFD-treated Sirt7^F/F^ mice to Exendin-4-stimulated insulin secretion, an effect that was markedly diminished in Sirt7βKO islets (**Fig. 4I-J**). In addition, vitamin D elevated islet insulin content in control islets but not in islets from HFD-treated Sirt7βKO mice (**Fig. 4K**). Collectively, these findings establish that SIRT7 is a co-regulator of VDR and is required for the rescue of overnutrition-induced dysfunctional β cell by vitamin D.

**Figure 4.**
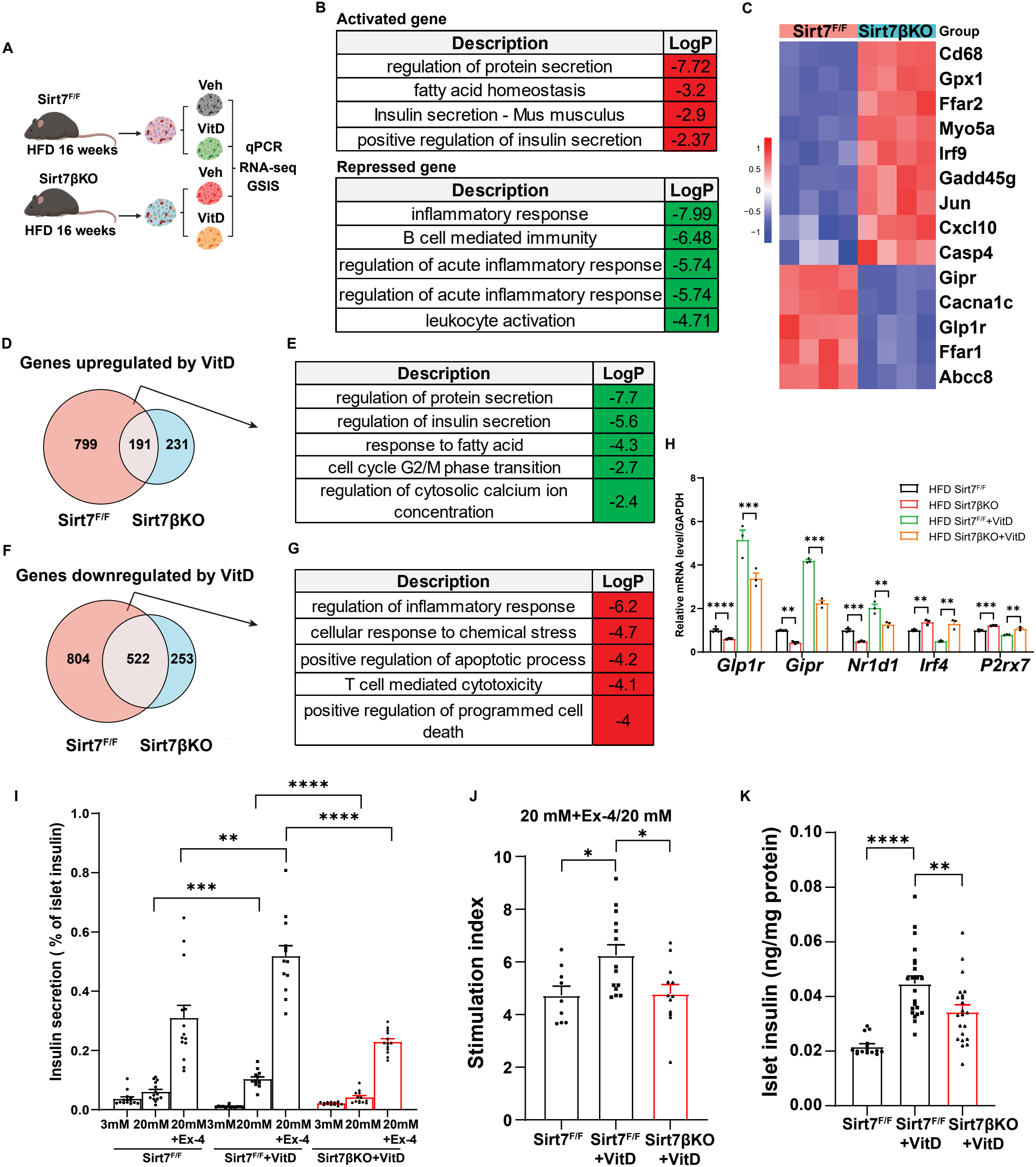
Vitamin D requires SIRT7 to preserve β cell function in islets under HFD-induced metabolic stress. A. Schematic of experimental design in B-K: islets isolated from female Sirt7 F/F and Sirt7βKO mice fed with HFD were treated with vehicle or vitamin D for 24 hours, followed by qPCR, RNA-seq, or GSIS. Created in BioRender. Wu, J. (2026) https://BioRender.com/fybc0vf. B. Enriched GO categories of SIRT7-activated (top) or -repressed (bottom) genes in islets isolated from HFD-fed female Sirt7^F/F^ and Sirt7βKO mice. C. Heatmap showing expression of selected differentially expressed functional genes. D. Venn diagram of vitamin D-activated genes in Sirt7^F/F^ islets (red) or Sirt7βKO islets (blue). E. Enriched GO categories of SIRT7-dependent, vitamin D-activated genes from (D). F. Venn diagram of vitamin D-repressed genes in Sirt7^F/F^ islets (red) or Sirt7βKO islets (blue). G. Enriched GO categories of SIRT7-dependent, vitamin D-repressed genes from (F). H. qPCR of expression of selected genes in islets from HFD-fed Sirt7^F/F^ or Sirt7βKO mice treated with or without Vitamin D *in vitro* (HFD Sirt7^F/F^ *Glp1r, Gipr*, HFD Sirt7βKO *Gipr*, *P2rx7*: n = 4 biological replicates; other genes: n = 3 biological replicates). p_Glp1r_ (Sirt7βKO vs Sirt7^F/F^) = 0.0007, p_Gipr_ (Sirt7βKO vs Sirt7^F/F^) = 2.79276E-06, p_Nr1d1_ (Sirt7βKO vs Sirt7^F/F^) = 0.0005, p_Irf4_ (Sirt7βKO vs Sirt7^F/F^) = 0.0006, p_P2rx7_ (Sirt7βKO vs Sirt7^F/F^) = 0.0005, p_Glp1r_ (Sirt7βKO+VitD vs Sirt7^F/F^+VitD) = 0.0197, p_Gipr_ (Sirt7βKO+VitD vs Sirt7^F/F^+VitD) = 0.0004, p_Nr1d1_ (Sirt7βKO+VitD vs Sirt7^F/F^+VitD) = 0.0087, p_Irf4_ (Sirt7βKO+VitD vs Sirt7^F/F^+VitD) = 0.0014, p_P2rx7_ (Sirt7βKO+VitD vs Sirt7^F/F^+VitD) = 0.0031. I. *Ex vivo* GSIS of isolated islets from female HFD-fed Sirt7^F/F^, and Sirt7βKO mice treated with vitamin D, stimulated with 20 mM glucose or 20 mM glucose+Exendin-4 (HFD Sirt7^F/F^: n = 15 biological replicates, HFD Sirt7^F/F^+VitD: n = 12 biological replicates, HFD Sirt7βKO+VitD ^F^: n = 13 biological replicates). p_20mM_ (Sirt7^F/F^+VitD vs Sirt7^F/F^) = 0.0009, p_20mM+Ex4_ (Sirt7^F/F^+VitD vs Sirt7^F/F^) = 0.0010, p_20mM_ (Sirt7^F/F^+VitD vs Sirt7βKO +VitD) = 1.43271E-06, p_20mM+Ex4_ (Sirt7^F/F^+VitD vs Sirt7βKO +VitD) = 4.99362E-08. Data for HFD-fed Sirt7^F/F^ is from Figure 2L. J. Stimulation index (20 mM glucose+Exendin-4/20 mM glucose) from (I) (HFD Sirt7^F/F^: n = 9 biological replicates, HFD Sirt7^F/F^+VitD: n = 14 biological replicates, HFD Sirt7βKO+VitD ^F^: n = 12 biological replicates). p (HFD Sirt7^F/F^+VitD vs HFD Sirt7^F/F^) = 0.0157, p (HFD Sirt7βKO+VitD vs HFD Sirt7^F/F^+VitD) = 0.0129. K. Insulin content of islets isolated from female HFD-fed Sirt7^F/F^, HFD-fed Sirt7^F/F^ and Sirt7βKO mice, treated with vitamin D *in vitro* (HFD Sirt7^F/F^: n = 15 biological replicates, HFD Sirt7^F/F^+VitD: n = 20 biological replicates, HFD Sirt7βKO+VitD ^F^: n = 20 biological replicates). p (HFD Sirt7^F/F^+VitD vs HFD Sirt7^F/F^) = 7.51325E-08, p (HFD Sirt7βKO+VitD vs HFD Sirt7^F/F^+VitD) = 0.0075. All data are represented as mean ± SEM, with statistical analysis performed by DESeq2 (two-sided test) with Benjamini-Hochberg adjustment for multiple testing (FDR < 0.05) (B, C, D-G), one-way ANOVA (H-K) (****p < 0.0001, ***p < 0.001, **p < 0.01, *p < 0.05).

### β cell specific SIRT7 is required for the vitamin D-mediated *in vivo* protection of islet dysfunction in female mice

Systemic administration of high dose vitamin D is able to rescue β cell dysfunction and loss in multiple diabetic mouse models^21^. Since we demonstrated the necessity of SIRT7 in vitamin D’s action on homeostatic and metabolically stressed β cells, we continued to examine whether SIRT7 in β cells is required for the pharmacological effects of vitamin D in rescuing β cell damage *in vivo*.

Sirt7^F/F^ and Sirt7βKO mice were treated with multiple low doses of streptozotocin (STZ) to induce partial β cell loss and inflammation. Each genotype group was administered I.P. either vehicle or vitamin D (**Fig. 5A**). β cell function was evaluated by weekly fasting glucose and IPGTT. The fasting glucose is reduced by vitamin D treatment in both Sirt7^F/F^ and Sirt7βKO mice (**Fig. 5B**). However, in female Sirt7^F/F^ mice, vitamin D treatment resulted in significant improvement of glucose intolerance (40.73% reduction in IPGTT AUC) (**Fig. 5C-D**). This beneficial effect, however, is dramatically diminished in female Sirt7βKO mice (18.3% reduction in IPGTT AUC) (**Fig. 5C-D**). Interestingly, the vitamin D-induced change in glucose tolerance is less pronounced between male SIRT7^F/F^ and Sirt7βKO mice (**Fig. 5E-G**), suggesting a sex-dependent role in VDR-SIRT7 axis. Lastly, immunostaining of INSULIN at endpoint showed that vitamin D significantly reduced β cell loss in female SIRT7^F/F^ mice but failed to do so in female Sirt7βKO mice (**Fig. H-I)**. Together, these findings suggest that in female, the *in vivo* pharmacological action of vitamin D requires SIRT7 to protect against β cell loss.

**Figure 5.**
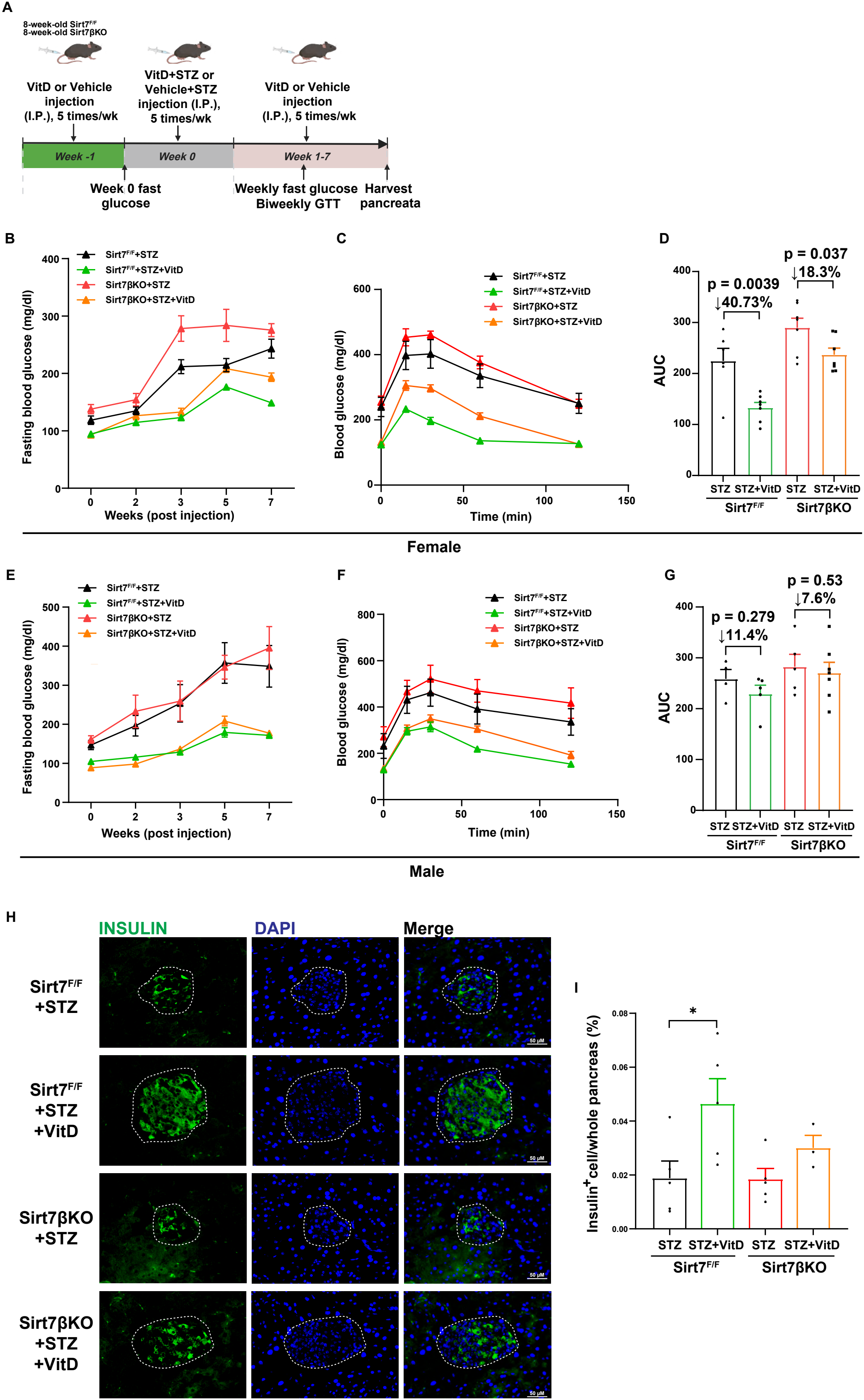
SIRT7-Vitamin D reverses β cell dysfunction *in vivo*. A. Schematic of experiment design for *in vivo* vitamin D (calcipotriol) administration in STZ-induced diabetic female Sirt7^F/F^ or Sirt7βKO mice. Created in BioRender. Wu, J. (2026) https://BioRender.com/fybc0vf. B. Fasting blood glucose in STZ-induced diabetic female Sirt7 F/F or Sirt7βKO mice administered with vehicle or vitamin D (Sirt7^F/F^: n = 5 animals/group, Sirt7βKO: n = 7 animals/group, Sirt7^F/F^+Cal: n = 7 animals/group, Sirt7βKO+Cal: n = 8 animals/group). C. IPGTT of STZ-induced diabetic female Sirt7 F/F or Sirt7βKO mice administered with vehicle or vitamin D (Sirt7^F/F^: n = 6 animals/group, Sirt7βKO: n = 7 animals/group, Sirt7^F/F^+Cal: n = 7 animals/group, Sirt7βKO+Cal: n = 7 animals/group). D. AUC from (C) (Sirt7^F/F^: n = 6 animals/group, Sirt7βKO: n = 7 animals/group, Sirt7^F/F^+Cal: n = 7 animals/group, Sirt7βKO+Cal: n = 7 animals/group). E. Fasting blood glucose level in STZ-induced diabetic male Sirt7 F/F or Sirt7βKO mice administered with vehicle or vitamin D (Sirt7^F/F^: n = 6 animals/group, Sirt7βKO: n = 5 animals/group, Sirt7^F/F^+Cal: n = 8 animals/group, Sirt7βKO+Cal: n = 7 animals/group). F. IPGTT of STZ-induced diabetic male Sirt7 F/F or Sirt7βKO mice administered with vehicle or vitamin D (Sirt7^F/F^: n = 5 animals/group, Sirt7βKO: n = 7 animals/group, Sirt7^F/F^+Cal: n = 4 animals/group, Sirt7βKO+Cal: n = 6 animals/group). G. AUC from (F) (Sirt7^F/F^: n = 5 animals/group, Sirt7βKO: n = 7 animals/group, Sirt7^F/F^+Cal: n = 4 animals/group, Sirt7βKO+Cal: n = 6 animals/group). H. IF staining of INSULIN (green) and DAPI (blue) in pancreas from STZ-induced diabetic female Sirt7^F/F^ or Sirt7βKO mice administered with vehicle or vitamin D. Scale bar, 50 µm. I. Quantification of Insulin^+^ cells in pancreas from STZ-induced diabetic female Sirt7^F/F^ or Sirt7βKO mice administered with vehicle or vitamin D (Sirt7^F/F^: n = 5 biological replicates, Sirt7βKO: n = 5 biological replicates, Sirt7^F/F^+Cal: n = 5 biological replicates, Sirt7βKO+Cal: n = 3 biological replicates). p (HFD Sirt7^F/F^+Cal vs HFD Sirt7^F/F^) = 0.0401. All data are represented as mean ± SEM, with statistical analysis performed by Student’s two-tailed t-test (D, G, I), or two-way ANOVA (B, C, E, F).

### Loss of SIRT7 reduced chromatin accessibility on CREs linked to essential β cell function genes

To evaluate the chromatin landscape changes upon SIRT7 loss, we first performed transposase-based sequencing (ATAC-seq) on Sirt7WT (hereinafter referred as **WT**), Sirt7KO, and Sirt7 rescue (cell line generated by expressing SIRT7 in Sirt7KO cell, hereinafter referred as **Sirt7RE**) INS1 cells (**Fig. 6A**). There are 5,344 SIRT7-activated peaks and 30,435 SIRT7-repressed peaks from ATAC seq (**Fig. 6A**). Genes associated with SIRT7-activated peaks are enriched in insulin secretion, and enriched motif are bound by islet function-related transcription factors including NKX6.1 and PDX1 (**Fig. 6B-C**). Genes associated with SIRT7-repressed peaks are enriched in cell death, and cell death and inflammatory regulation transcription factors including ATF3, JunB, and CHOP are identified as top-ranking motifs (**Fig. 6D-E**). By correlating ATAC-seq and RNA-seq datasets, we identified a cohort of genes of which the expression is repressed by SIRT7 (**Fig. 6F**). These genes are enriched in stress and immune response (**Fig. 6G**), such as *Nr4a3* (**Fig. 6H**). Together, these findings indicate that *independent* of vitamin D, SIRT7 is required for accessibility of a subset of CREs associated with the expression of β cell function genes.

**Figure 6.**
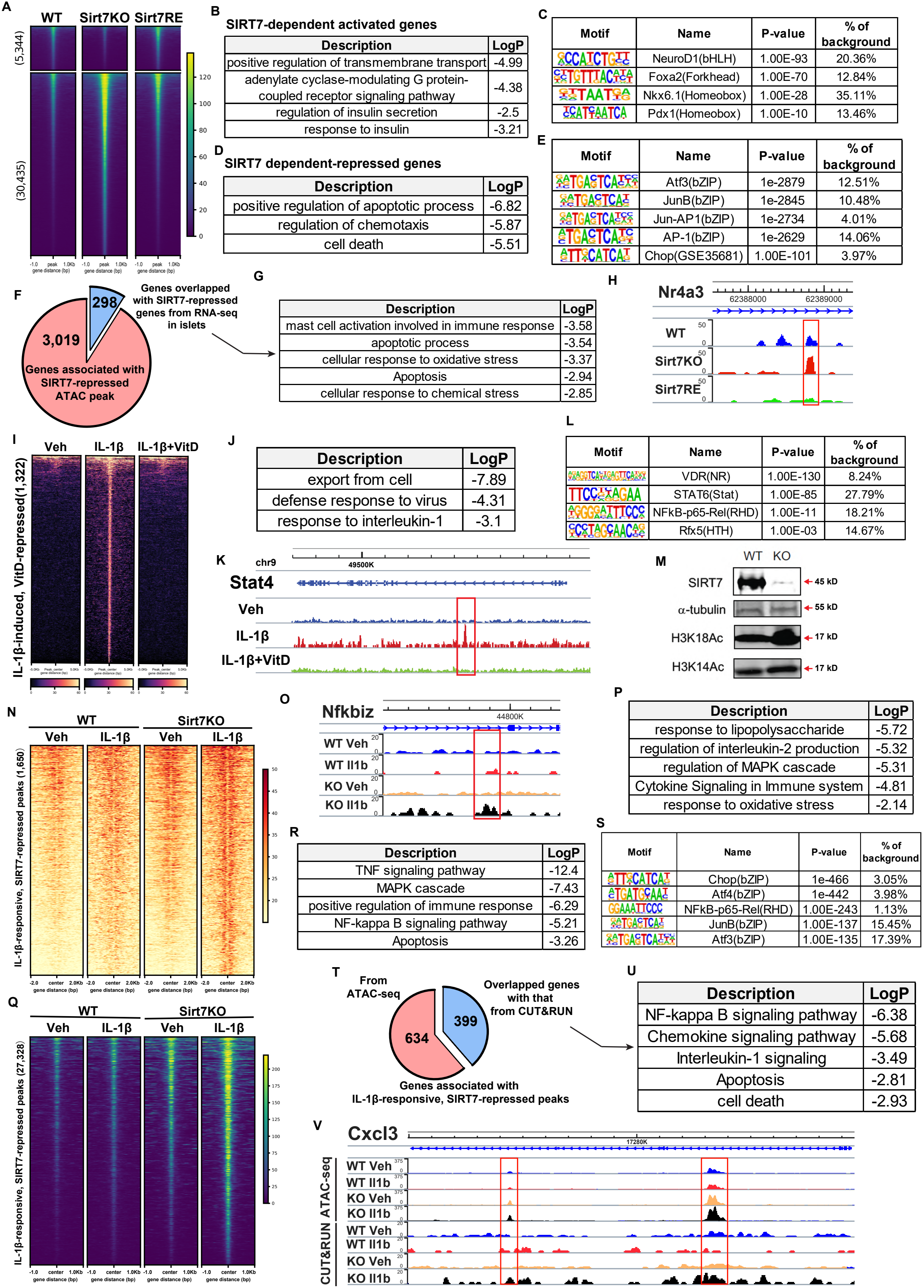
Identification of SIRT7-dependent chromatin accessibility and H3K18ac changes. A. Heatmap of differential accessible ATAC-seq peaks in Sirt7WT, Sirt7KO, and Sirt7RE INS1 cells. B. Enriched GO categories of genes associated with SIRT7-dependent induced ATAC-seq peaks. C. Enriched TF binding motifs of SIRT7-denpendent induced peaks. D. Enriched GO categories of genes associated with SIRT7-dependent repressed ATAC-seq peaks. E. Enriched TF binding motifs of SIRT7-denpendent repressed peaks. F. Pie chart showing the overlap between SIRT7-activated genes defined by RNA-seq in Sirt7βKO islets and genes associated with SIRT7-dependent induced ATAC-seq peaks. G. Enriched GO terms of overlapped genes from (F). H. Genome tracks showing ATAC-seq signals at *Nr4a3* loci. Red boxes indicate differential peaks. I. Heatmap of IL-1β-induced, vitamin D-repressed H3K18ac CUT&RUN peaks in vehicle, IL-1β, or IL-1β+vitamin D treated INS1 cells. J. Enriched GO categories of genes associated with peaks in (H). K. Gene tracks showing CUT&RUN peaks of *Stat4* in vehicle, IL-1β, and IL-1β+vitamin D treated INS1 cells. L. Selected enriched TF binding motifs of vitamin D-dependent peaks in (H). M. Western blot of SIRT7, H3K18ac, and H3K14Ac in Sirt7WT and Sirt7KO INS1 cells. N. Heatmap of H3K18ac CUT&RUN peaks induced by IL-1β and repressed by SIRT7 in Sirt7WT and Sirt7KO INS1 cells. O. Gene tracks showing CUT&RUN peaks of *Nfkbiz* in (N). P. Enriched GO terms of genes associated with peaks in (N). Q. Heatmap pf ATAC seq peaks induced by IL-1β and repressed by SIRT7 in Sirt7WT and Sirt7KO INS1 cells. R. Enriched GO terms of genes associated with peaks in (Q). S. Selected enriched TF binding motifs of peaks in (Q). T. Pie chart showing the overlapped genes associated with IL-1β-responsive, SIRT7-repressed peaks between ATAC-seq and CUT&RUN. U. Enriched GO terms of overlapped genes in (T). V. Gene tracks showing ATAC-seq and CUT&RUN peaks of *Cxcl3*. All statistical analysis are performed by DESeq2 (two-sided Wald test) with Benjamini-Hochberg adjustment for multiple testing (FDR < 0.05) (A, I, N, Q), one-sided Fisher’s exact test with Benjamini-Hochberg adjustment (B, D, G, J, P, R, U), one-sided binomial test with Benjamini-Hochberg adjustment (C, E, L, S).

### SIRT7 deacetylates H3K18ac to repress inflammation gene expression in β cells

In contrast to other extensively studied sirtuins, SIRT7 does not deacetylate classic histone acetylation sites such as H3K27ac, H3K14ac, or H3K9ac^39,50^. Previous works have proved that SIRT7-mediated deacetylation of H3K18ac activates multiple processes related to pro-oncogenic and senescence^39,44^. The role of this modification as well as SIRT7’s role, is less clear in islet inflammation. To elucidate the role of H3K18ac in stressed β cells, we performed H3K18ac CUT&RUN in INS1 cell treated with vehicle, IL-1β, and IL-1β+vitamin D. We identified 1,322 IL-1β-induced vitamin D-repressed H3K18ac peaks (**Fig. 6I**). Genes associated with these peaks are related to inflammatory response (**Fig. 6J**), including essential genes such as *Stat4* (**Fig. 6K**). Motif analysis of these peaks showed the enrichment of the canonical VDR motif (**Fig. 6L**), suggesting that vitamin D causes deacetylation of H3K18Ac induced by IL-1β.

To dissect the correlation between SIRT7-mediated deacetylation of H3K18ac and the protection against inflammation in β cells, we first confirmed that loss of SIRT7 elevated global H3K18ac but not other acetylation such as H3K14ac in INS1 cells (**Fig. 6M**). Next, we performed CUT&RUN of H3K18ac on Sirt7WT and Sirt7KO INS1 cells treated with or without IL-1β. We identified 1,650 IL-1β-induced H3K18ac peaks were further induced when SIRT7 is lost (**Fig. 6N**), such as CREs at *Nfkbiz* locus (**Fig. 6O**). Overall, these SIRT7-dependent H3K18ac sites are related to inflammation responses (**Fig. 6P**). Additionally, we performed ATAC-seq on Sirt7WT and Sirt7KO INS1 cells treated with or without IL-1β, and identified 27,328 IL-1β-induced peaks further induced by Sirt7 deficiency (**Fig. 6Q**). Genes associated with those peaks are related to apoptosis and multiple immune pathways including NF-kB and TNF signaling pathway (**Fig. 6R**). Top-ranking enriched motifs include transcription factors related to cell death and immune signaling pathway, including CHOP, ATF3, RelA, and JunB (**Fig. 6S**). By integrating the IL-1β induced, SIRT7-repressed peaks from ATAC seq and H3K18ac CUT&RUN, we identified a substantial subset of overlapped genes associated with two groups of peaks (**Fig. 6T**). Most enriched Gene Ontology (GO) categories include chemokine signaling and cell death (**Fig. 6U**), such as *Cxcl3* (**Fig. 6V**), further supporting the functionality of the SIRT7-directed H3K18ac at regulating inflammatory responses in β cells. Taken together, we concluded that SIRT7 represses H3K18ac at the CREs related to inflammation-induced genes.

### Boosting intracellular NAD+-SIRT7 axis enhances vitamin D’s action on inflammatory β cells

NAD+ is critical for islet function in homeostasis, serving as a metabolic rheostat through pathways involving mitochondrial redox, PARP activity, and the Sirtuin family^36^. Based on expression of enzymes involved in NAD+ synthesis pathways, the production of intracellular NAD+ in β cells relies primarily on the salvaging pathway (**Fig. 7A**), suggesting that we could manipulate the NAD+ level in β cells by targeting NAMPT or supplementing NAD+ precursors. Notably, we observed a significant reduction of intracellular level of NAD+ in cytokine-stressed INS1 cells (**Fig. 7B**), suggesting that insufficient supply of intracellular NAD+ could be relevant to β cell dysfunction. Since SIRT7 is an NAD+-dependent deacetylase, we hypothesized that intracellular NAD+ levels serve as a limiting factor for cytoprotective capacity of SIRT7 against β cell failure. We found that the NAD+ content in cultured INS1 cells can be boosted by NMN^33^ or SBI-797812^51^, a NAMPT agonist, in β cells (**Fig. 7C**). Next, we incubated cytokine mix-stressed INS1 cells with NMN or SBI-797812, and assessed insulin secretion capacity. Cytokines impaired insulin secretion, whereas both NMN and SBI elevated the insulin secretion capacity (**Fig. 7D**). Next, we applied FK866^52^, a widely used NAMPT inhibitor, in INS1 cells to deplete intracellular NAD+. RNA-seq data showed that vitamin D repressed target genes such as *Csf1, Lif, Nfkb1a, and Cxcl3* in control cells but failed to do so in NAD+ depleted INS1 cells (**Fig. S4C)**, suggesting that the repressive function of vitamin D required sufficient intracellular NAD+ concentration. Conversely, when utilizing SBI or NMN to increase the NAD+ level in *ex vivo* cultured mouse islets, we identified 50 vitamin D-repressed genes that were further repressed by NMN and SBI (**Fig. 7E**), many related to inflammatory pathways (**Fig. 7F**). By comparing the downregulated IL-1β-induced genes in vitamin D and Vitamin D+NMN treated mouse islets, we found the overlapped genes are related to inflammatory response. A large cohort of genes are further repressed by NMN with the presence of vitamin D, and those genes are enriched in apoptotic process, regulation of immune systems process, and T cell activation (**Fig. S4D**). Next, to determine whether SIRT7 is required for this NAD+ boosting effect, we treated CM-stressed islets from Sirt7^F/F^ or Sirt7βKO mice with vehicle or NMN. NMN boosts insulin secretion in CM stressed Sirt7^F/F^ islets but not Sirt7βKO islets (**Fig. 7G**). Lastly, we tested whether boosting NAD+ could further enhance vitamin D’s function. Indeed, in islets from SIRT7^F/F^ mice, adding NMN on top of vitamin D further increased high glucose- and Exendin-4-stimulated insulin secretion (**Fig. 7H**). Most importantly, the improvement of vitamin D function by NMN is lost in Sirt7βKO islets. Therefore, we concluded that boosting the NAD+ level enhances the potency of vitamin D in rescuing dysfunctional β cells. While NAD+ boosting may induce pleiotropic downstream consequences in β cells, part of these effects, especially its role as vitamin D potentiator, is dependent on SIRT7.

**Figure 7.**
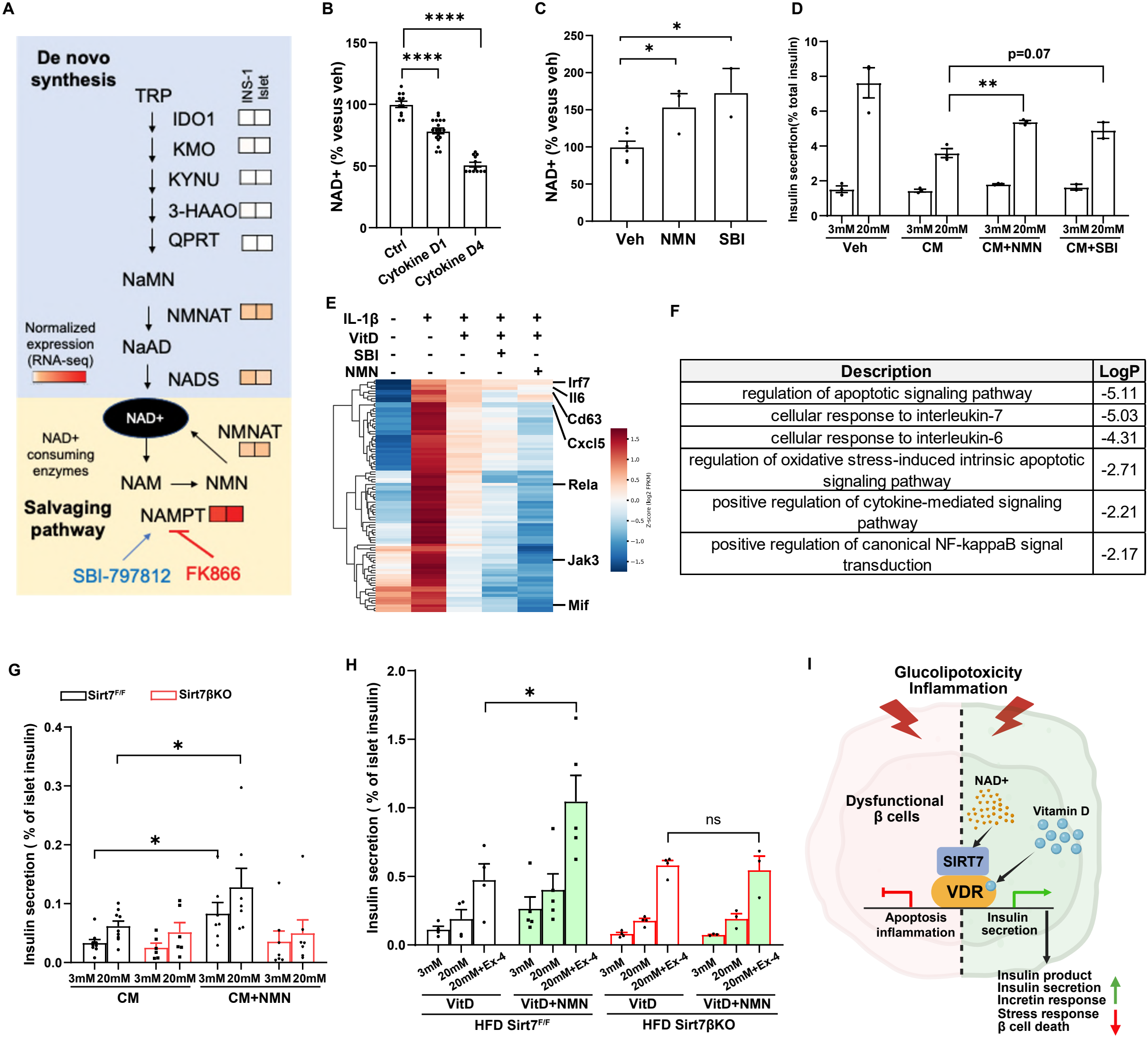
Boosting intracellular NAD^+^-SIRT7 axis enhances insulin secretion in dysfunctional β cells. A. Graphic summary of expression of enzymes in *de novo* synthesis and salvage pathway of NAD^+^ synthesis based on RNA-seq from INS1 or mouse islets. B. Intracellular level of NAD^+^ in CM-stressed INS1 cells (Control: n = 12 biological replicates, Cytokine D1: n = 18 biological replicates, Cytokine D4: n = 12 biological replicates). p (Cytokine D1 vs Control) = 1.12667E-06, p (Cytokine D1 vs Control) = 3.84176E-13. C. Intracellular level of NAD^+^ INS1 cells treated with vehicle, SBI-797812 (SBI) or NMN (Vehicle: n = 6 biological replicates, NMN: n = 3 biological replicates, SBI797812: n = 2 biological replicates). p (NMN vs Vehicle) = 0.0137, p (SBI797812 vs Vehicle) = 0.0127. D. *Ex vivo* GSIS of Sirt7adCtrl and Sirt7adKO islets treated with CM, CM+NMN, or CM+SBI (Vehicle: n = 3 biological replicates, CM: n = 3 biological replicates, CM+NMN: n = 3 biological replicates, CM+SBI: n = 2 biological replicates). p_20 mM_ (CM+NMN vs CM) = 0.0028. E. Heatmap of genes suppressed by vitamin D and further suppressed by SBI or NMN in mouse islets. F. Enriched GO terms of genes from (E). G. *Ex vivo* GSIS of cytokine or CM+NMN-treated islets from lean Sirt7^F/F^ or Sirt7βKO mice (Sirt7^F/F^+CM: n = 9 biological replicates, Sirt7βKO+CM: n = 6 biological replicates, Sirt7^F/F^+CM+NMN: n = 7 biological replicates, Sirt7βKO+CM+NMN: n = 8 biological replicates). p_3mM_ (Sirt7^F/F^+CM+NMN vs Sirt7^F/F^+CM) = 0.0153, p_20mM_ (Sirt7^F/F^+CM+NMN vs Sirt7^F/F^+CM) = 0.0456. H. *Ex vivo* GSIS at 3 mM, 20 mM glucose, and 20 mM glucose+Exendin-4 of vitamin D (1α,25-Dihydroxyvitamin D_3_) or vitamin D+NMN treated islets from Sirt7^F/F^ or Sirt7βKO mice fed with HFD (Sirt7^F/F^ HFD+VitD: n = 4 biological replicates, Sirt7βKO+ HFD+VitD: n = 4 biological replicates, Sirt7^F/F^ HFD+VitD+NMN: n = 5 biological replicates, Sirt7βKO+ HFD+VitD+NMN: n = 3 biological replicates). p_3mM_ (Sirt7^F/F^ HFD+VitD+NMN vs Sirt7^F/F^ HFD+VitD) = 0.04842. I. Schematic model depicting NAD^+^-SIRT7-VDR axis in repressing proinflammatory gene expression. Created in BioRender. Wu, J. (2026) https://BioRender.com/fybc0vf. All data are represented as mean ± SEM, with statistical analysis performed by DESeq2 (two-sided test) with Benjamini-Hochberg adjustment for multiple testing (FDR < 0.05) (E, F), Student’s two-tailed t-test (B, C), or one-way ANOVA (D, G, H) (****p < 0.0001, **p < 0.01, *p < 0.05).

Altogether, our findings demonstrate that the NAD+-SIRT7-VDR axis constitutes a vital metabolic-epigenetic checkpoint. Boosting intracellular NAD+ levels enhances vitamin D function through SIRT7, thereby fortifying the β cell against inflammatory and metabolic stress (**Fig. 7I**).

### Inhibition of SIRT7 impairs β cell function in human islets

To address whether SIRT7 expression is altered in islets from T2D patients, we performed IF staining of SIRT7 and insulin on non-diabetic human pancreas section and type 2 diabetic human pancreas section (**Fig. 8A**). SIRT7 protein level is significantly reduced in T2D islets (**Fig. 8A-B**). To further assess the impact of SIRT7 on human islet function, we treated human islets (3 individual subjects) with SIRT7 inhibitor^53^ and performed *ex vivo* GSIS, western blot of H3K18Ac, and qPCR of functional genes. GSIS results indicated that inhibition of SIRT7 impairs high glucose-induced insulin secretion in human islets (**Fig. 8C**, **S5A, S5D**). Consistent with mouse islets, H3K18Ac level increase after SIRT7 inhibitor treatment (**Fig. 8D, S5B, S5E**). mRNA level of key genes related to islet function, including *NKX6-1* and *NEUROG3*, are significantly decreased upon SIRT7 inhibitor treatment (**Fig. 8E, S5C, S5F**). Together, consistent with the phenotype observed in Sirt7 knockout mouse, inhibition of SIRT7 in human islets leads to impaired insulin secretion function.

**Figure 8.**
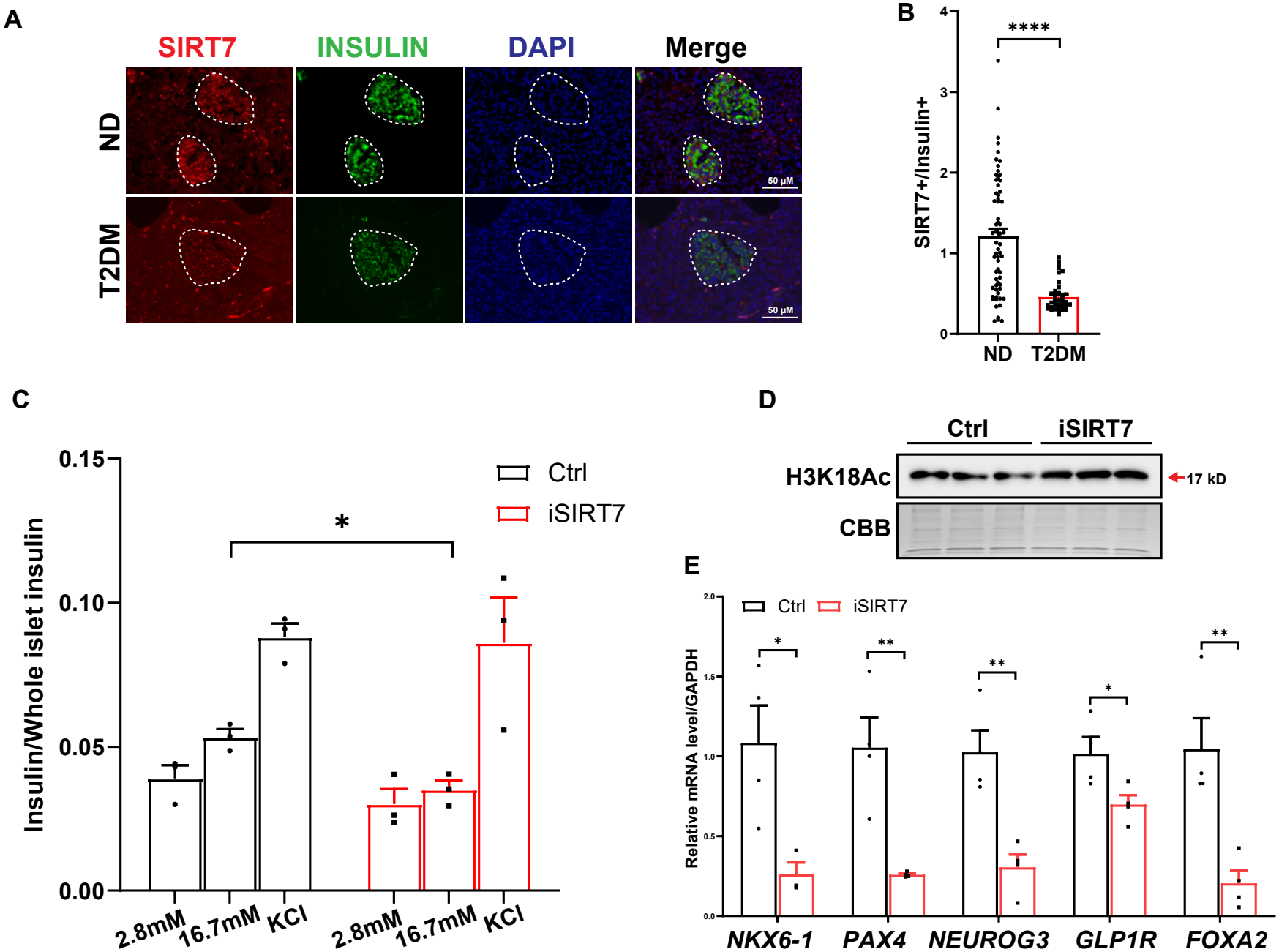
Inhibition of SIRT7 impairs human islet function. A. Representative images of immunofluorescence staining of INSULIN (green), SIRT7 (red), and DAPI (blue) in human pancreas section showing localization of nuclear SIRT7 in β cells from nondiabetic and T2DM donors. Scale bar, 50 µm. B. Quantification of SIRT7^+^/Insulin^+^ cells in pancreas from nondiabetic and T2DM donor (ND: n = 63 biological replicates, T2DM: n = 43 biological replicates). p = 1.55178E-09. C. *Ex vivo* GSIS at 2.8 mM, 16.7 mM glucose and 16.7 mM glucose+20 mM KCl of human islets (human subject 1, Ctrl: n= 3 replicates, iSIRT7: n= 3 replicates). p_16.7mM_ = 0.0117. D. Western blot of H3K18Ac in human islets treated with vehicle or SIRT7 inhibitor normalized with Coomassie blue staining (human subject 1, n= 3 replicates). E. qPCR showing representative genes in human islets treated with vehicle or SIRT7 inhibitor (human subject 1, iSIRT7 NKX6-1: n = 3 biological replicates, other genes: n = 4 biological replicates). p_NKX6-1_ (iSIRT7 vs Ctrl) = 0.0109, p_PAX4_ (iSIRT7 vs Ctrl) = 0.0004, p_NEUROG3_ (iSIRT7 vs Ctrl) = 0.0156, p_GLP1R_ (iSIRT7 vs Ctrl) = 0.0311, p_FOXA2_ (iSIRT7 vs Ctrl) = 0.0073. All data are represented as mean ± SEM, with statistical analysis performed by Student’s two-tailed t-test (B, E), or one-way ANOVA (C) (****p < 0.0001, **p < 0.01, *p < 0.05).

## Discussion

In this study, we identify SIRT7 as an indispensable epigenetic cofactor that integrates vitamin D and NAD+ signaling to preserve pancreatic β cell secretory capacity and stress responses. These findings highlight the NAD+-SIRT7-VDR axis as a metabolic-epigenetic interface that protects β cell function in homeostatic and diabetic contexts.

To date, research on SIRT7 has primarily focused on its metabolic function in the liver and adipose tissue, where it serves as a key modulator of glucose and lipid flux^43,54^. However, the regulatory landscape of SIRT7 in other peripheral tissues remains poorly characterized. Notably, despite evidence confirming the abundance of SIRT7 in human pancreatic tissue^55^, a systematic evaluation of its role in pancreatic endocrine function is missing. A major finding of this work is that SIRT7 is required in β cells for maintaining insulin secretion and glucose tolerance. β cell-specific deletion of *Sirt7* leads to impaired insulin secretion and glucose intolerance in lean mice. These phenotypes are markedly exacerbated under metabolic stress induced by high-fat diet challenge. Transcriptomic analyses reveal that SIRT7 loss simultaneously disrupts multiple processes of the insulin secretory machinery (glucose sensing, ion channel activity, vesicle docking, and incretin responsiveness) while inducing inflammation, ER stress, and cell death pathways. This coordinated transcriptional response suggests that SIRT7 sustains a gene regulatory network responsible for β cell identity and function.

We further identified SIRT7 as an essential co-regulator of vitamin D signaling in β cells. The vitamin D signaling has been implicated in islet function and survival^16,30,56^. Extensive research has established the vitamin D receptor (VDR) as a critical guardian of islet integrity^30^; its activation is known to enhance insulin synthesis^48^, modulate calcium handling^48,56^, and provide robust anti-apoptotic effects against cytokine-induced stress^21,47^. Furthermore, clinical and preclinical studies have demonstrated that vitamin D signaling mitigates local inflammation by inhibiting the NF-κB pathway and reducing oxidative stress within the islet microenvironment^5,21,57,58^. However, the molecular determinants specifying the epigenetic and transcriptional output in stressed β cells have yet to be determined. We show that SIRT7 interacts with VDR in a ligand-dependent manner and is required for a majority of vitamin D-induced transcriptional responses in islets. Loss of SIRT7 markedly blunts vitamin D-mediated activation of genes involved in vesicle trafficking and insulin secretion, as well as vitamin D-dependent repression of inflammatory and apoptotic genes. Functionally, SIRT7 deficiency abolishes the ability of vitamin D to restore insulin secretion and preserve islet insulin content under cytokine- or diet-induced stress *ex vivo* and *in vivo*. These findings establish SIRT7 as a critical determinant of vitamin D efficacy in β cells and provide a mechanistic explanation for vitamin D action in diabetic islets. In addition, we found that H3K18ac, a specific histone substrate deacetylated by SIRT7, acts as a stress-responsive histone modification that is elevated by inflammatory stress and selectively erased by vitamin D in a SIRT7-dependent manner. This mechanism underscores a specialized role for SIRT7 in fine-tuning inflammatory chromatin states in β cells.

While the SIRT7-dependent, vitamin D-activated genes include a large number of insulin secretion related genes, it is likely that SIRT7 also regulates gene expression in a VDR-independent manner. Indeed, when examining the SIRT7-dependent chromatin accessibility changes without vitamin D, we found that SIRT7-dependent CREs are enriched for binding motifs of transcription factors such as NKX6.1 and NEUROD1, suggesting that SIRT7 also contributes to maintaining a permissive chromatin landscape required for β cell specialization.

NAD+ is a well-established regulator of pancreatic islets. Boosting the intracellular level of NAD+ by in vitro treatment of Nicotinamide riboside (NR) or nicotinamide mononucleotide (NMN), both precursors to NAD+, have been shown to maintain insulin secretion capacity and protect islet function under stress^33,59–62^. Our findings suggest that the activity of the VDR-SIRT7 axis is dependent on intracellular NAD+ level, which is reduced in cytokine-stressed β cells. Pharmacological elevation of NAD+ enhances insulin secretion and partially restores β cell function under inflammatory stress. These effects are largely lost upon β cell-specific deletion of SIRT7. Most importantly, boosting NAD+ further potentiates the vitamin D action in promoting islet function in a SIRT7-dependent manner, revealing a cooperative relationship between metabolic state and nuclear hormone signaling. These findings suggest that NAD+ availability acts as a rheostat that tunes the epigenetic capacity of β cells to respond to protective signals, with SIRT7 serving as a key molecular sensor of this metabolic input.

In this study, our data supports a context-dependent model in which SIRT7 governs β-cell adaptation to stress. In homeostasis, SIRT7 maintains a permissive chromatin state at CREs enriched for β-cell lineage factors, including NKX6.1, PDX1, and NEUROD1, and supports the coordinated expression of genes acting at multiple steps of GSIS, from ion-channel and Ca^2+^ signaling (*Abcc8*, *Cacna1c*, and *Cacna1d*), to granule maturation, docking, and exocytosis (*Pcsk2*, *Vamp2*, *Pclo*, and *Rab3a*), and incretin responsiveness (*Glp1r* and *Gipr*). Consequently, the secretory defect reflects cumulative impairment across the insulin-secretory network. On the other hand, under metabolic and inflammatory stress, IL-1β elevated H3K18ac at CREs associated with NF-κB/TNF signaling, ER stress, chemokine production, and apoptosis, whereas SIRT7 opposes this transition by deacetylating H3K18ac at a subset of inflammatory loci. We propose that vitamin D/VDR provides context or locus specificity to NAD+-SIRT7 axis, whereas maintenance of β-cell identity-associated regulatory elements involve vitamin D signaling but also include other β cell lineage transcription factors. Because cytokine stress reduces intracellular NAD+, diminished SIRT7 catalytic capacity could simultaneously weaken the secretory program and release inflammatory chromatin, creating a feed-forward transition from β-cell dysfunction to failure.

Our *in vivo* data also revealed an unexpected sex-dependent dimorphism of the VDR-SIRT7 pathway. Vitamin D-mediated protection against β cell loss and glucose intolerance is markedly attenuated in female Sirt7βKO mice, whereas the differences are less pronounced in males (Fig. 5D and **G**). Recent studies suggest that nutrient-sensing pathways often exhibit sexually dimorphic patterns in response to metabolic stress, with females frequently showing distinct epigenetic landscapes in islet-specific gene promoters^63,64^. Mechanistically, estrogen has been shown to synergistically enhance VDR expression and signaling, potentially making the female islet more reliant on the VDR-SIRT7 axis for stress resilience^65,66^. Consequently, loss of SIRT7 may lead to a more severe phenotype. Lastly, inherent sex-specific differences in NAD+ homeostasis^67,68^ may also render female β cells more sensitive to the NAD+-dependent activity of SIRT7. The underlying mechanisms of sex-specific roles of vitamin D and NAD+ homeostasis warrant further investigation.

Several questions remain unresolved in this study. First, our data from Sirt7^F/F^, Rip-cre and Sirt7βKO mice fed with normal chow (NC) or HFD confirmed that whole body metabolic phenotypes observed in Sirt7βKO mice are unlikely to be confounded by potential hypothalamic Rip-cre activity, and can be attributed mostly to Sirt7 deletion in pancreatic β cells. However, our result does not rule out the possibility that Rip-cre could cause transient or subtle changes in feeding behavior, which can be a potential confounder. Second, although transcriptional and functional data indicate that SIRT7 deficiency impairs *Glp1r* expression and blunts Exendin-4-stimulated insulin secretion, whether this deficiency affects the GLP-1 pathway remains to be determined. Therefore, future studies will be needed to assess GLP-1R protein levels and downstream signaling events, such as cAMP production and PKA activation, to fully examine the mechanistic link between SIRT7 and GLP-1 signaling. Third, in this study, we characterized (1) SIRT7-dependent chromatin accessibility changes at CREs of insulin secretion genes, and (2) SIRT7-dependent H3K18ac dynamics specifically at inflammatory gene CREs under IL-1β treatment. Whether the downstream changes are entirely the direct effect of SIRT7 occupancy and enzyme activity, or caused by additional secondary responses remains to be determined in future studies. Lastly, although the binding motif of VDR is highly enriched in our ATAC-seq, it is likely that vitamin D-induced genes and ATAC-seq peaks include both direct targets of VDR and indirect, secondary targets. A combination of genetic models and chromatin assays will be needed in future studies to dissect the direct action of VDR in mediating the NAD+-SIRT7 effects.

Together, we dissected the role of SIRT7 as a novel VDR co-repressor to regulate vitamin D signaling in β cell protection, and the SIRT7-dependent role of NAD+ in regulating chromatin states and connecting metabolic dynamics to epigenetic control of transcription. Furthermore, pharmacological experiments determined how the vitamin D and NAD+ pathways converge at VDR-SIRT7 to protect β cells. Therefore, these results help establish a model of how hormones and metabolites integrate at the chromatin level to regulate cellular function. Future studies will be needed to determine whether modulation of this axis can be safely and effectively leveraged in human islets and in clinical settings of metabolic disease.

## Lead contact

Further information and requests for resources and reagents should be directed to and will be fulfilled by the lead contact, Zong Wei.

## Author contributions

J.W., and Z.W. designed the study. J.W. performed *in vivo* and *ex vivo* mouse studies, RNA-seq, ATAC-seq, mass spectrometry, and molecular studies. J.W., Z.L., C.A., T.N., and G.P. performed immunofluorescence staining and analysis. S.B.O. performed *in vivo* mouse studies. X.S. performed *ex vivo* studies. L.W. performed ATAC-seq and CUT&RUN studies. J.W., L.W. and Z.W. performed computational analysis. A.V.M. provided resources. J.W. and Z.W. wrote the manuscript with input from all authors.

## Method details

### Animals and treatments

All mice were housed in a 12-h light-dark cycle at an ambient temperature of 23 °C. Mouse experiments were approved by the Institutional Animal Care and Use Committee (IACUC) at Mayo Clinic Arizona. β cell-specific *Sirt7* deletion was generated by crossing Sirt7^F/F^ mice with Rip-Cre mice. Fasting blood glucose and body weight were measured at 8 weeks of age. For high-fat diet treatment, 8-week-old Sirt7^F/F^ and Sirt7βKO mice were fed with 60% fat diet paste (BioServ, S1850) for 16 weeks. Fasting blood glucose was measured after 16 weeks HFD. For the Streptozotocin (STZ) experiment, mice were fasted for 4 hours before receiving an intraperitoneal injection of STZ (Targetmol, T1507) dissolved in citrate buffer (pH 4.5) at doses of 40 mg/kg body weight for 5 days. For calcipotriol treatment, mice were intraperitoneally injected with calcipotriol dissolved in PBS at the dose of 60 µg/kg. Fasting blood glucose was measured every 2 weeks. Mice were fasted for 16 h before blood glucose levels were monitored. For pancreatic insulin content, insulins were extracted via acid-ethanol solution (1.5% HCl in 70% ethanol), measured by Mouse Ultrasensitive Insulin ELISA kit (ALPCO, Catalog 80-INSMSU-E10), and normalized by the total protein amount measured by BCA protein assay kit (Pierce, 23225).

### Human islets

Human islets were obtained from Integrated Islet Distribution Program (RRID:SAMN57330353, RRID:SAMN58977884, RRID:SAMN60580732), where informed consent was obtained from donors. Only islets with ≥90% purity, ≥95% viability were used for experiments. For SIRT7 inhibitor treatment, human islets were incubated with 10 μM SIRT7 inhibitor (Targetmol, T39233) for 24 hours in RPMI-1640 medium (Sigma, R8758) supplemented with 10% FBS (Gibco, A5256701), 10 mM HEPES (Thomas scientific, C748G40), 1 mM sodium pyruvate (Gibco, 11360070), 1% NEAA, 100 U/mL penicillin/streptomycin at 37°C with 5% CO_2_.

### Cell line and culture

INS1 cells were cultured at 37°C in 5% CO_2_ in air in RPMI-1640 (Sigma Aldrich, R8758) supplemented with 10% (v/v) fetal bovine serum (Gibco, A5256701), 100 U/mL penicillin/streptomycin (Gibco, 15140122), 10 mM HEPES (Thomas scientific, C748G40), 2 mM L-glutamine (Gibco, 35050061), 1 mM sodium pyruvate (Gibco, 11360070), and 50 μM β-mercaptoethanol (Fisher, 21-985-023). For calcipotriol and cytokine treatment, INS1 cells were incubated with Calcipotriol (100 nM; Targetmol, T14856) for 1 hour prior to the incubation with IL-1β (1ng/ml), TNF-α (5 ng/ml), and IFN-ɤ (5 ng/ml) for 24 hours.

### Islets isolation and islet culture

Mouse pancreatic islets were isolated as previously described^69^. 0.5 mg/ml collagenase P (Sigma, 11249002001) diluted in HBSS buffer (Fisher, 14170161) and injected through the common bile duct. The perfused pancreas was collected and incubated at 37 °C for 21 min. Digested exocrine cells and intact islets were separated via centrifugation over Histopaque-1077 (Sigma, 10771), and intact islets were manually selected. Islets were allowed to recover from isolation and cultured in RPMI-1640 medium (Sigma, R8758) supplemented with 10% FBS (Gibco, A5256701), 8 mM glucose (Thomas scientific, C829V19), 2 mM L-glutamine (Gibco, 35050061), 100 U/mL penicillin/streptomycin (Gibco, 15140122), 1 mM sodium pyruvate (Gibco, 11360070), and 10 mM HEPES (Thomas scientific, C748G40) at 37°C with 5% CO_2_ for 12-48 hours. Islet insulins were extracted via acid-ethanol solution (1.5% HCl in 70% ethanol), measured by Mouse Ultrasensitive Insulin ELISA kit (ALPCO, Catalog 80-INSMSU-E10), and normalized by the total protein amount measured by BCA protein assay kit (Pierce, 23225).

### Mouse pancreata Histology

Pancreata of 8-week-old Sirt7^F/F^ and Sirt7βKO mice fed with normal chow-fed, and 16-week-HFD-fed Sirt7^F/F^ and Sirt7βKO mice were removed and fixed with 10% neutral buffered formalin (Fisher, SF100-4) overnight at 4°C. Tissues were transferred to 70% ethanol and embedded in paraffin. H&E staining was performed by Mayo Clinic Arizona Histology core. For immunofluorescence staining, paraffin sections were dewaxed and subjected to Antigen Retrieval Buffer (100x Citrate Buffer, Abcam) in a pressure cooker at 110°C for 20 min. Sections were permeabilized (PBS 0.1% Triton X-100) and blocked (10% normal donkey serum, 0.1% Triton X-100 in PBS) for 2 h at room temperature. All subsequent washing was done gently by pipetting PBS directly into and out of circled pancreata sections. Sections were incubated with anti-insulin (1:100; ThermoFisher, PA1-26938) and anti-glucagon (1:200; Sigma, G2654) antibodies overnight at 4°C, followed by corresponding Alexa Fluor conjugated secondary antibodies for 2 h at room temperature. The nuclei were counterstained with DAPI (1:2500; Cayman, 14285). Images were obtained using an Olympus IX83 inverted fluorescence microscope (cellSens Dimension software). Islet area and quantification of the Insulin^+^ and glucagon^+^ cells was performed using Fiji/ImageJ.

### Human pancreata histology

Human pancreata from patients with T2DM and Non-diabetes controls were procured from Mayo Clinic autopsy archives. Parafilm-embedded pancreas sections (0.4 µm) were dewaxed and subjected to antigen retrieval using Antigen Unmasking Solution (Vector Laboratories, H-3300), permeabilization (TBS 20% Triton X-100) for 30 min at 4°C, block (10% donkey serum in PBS) overnight at 4°C. Sections were incubated with anti-insulin (Rabbit monoclonal, 1:100; Cell Signaling, 3014S) and anti-SIRT7 (Mouse monoclonal, 1:100; Santa Cruz Biotechnology, sc-365344) overnight at 4°C, followed by corresponding secondary antibodies FITC-donkey anti-rabbit (1:200, Jackson ImmunoResearch, 711-096-152) and Cy3-donkey anti-mouse (1:200, Jackson ImmunoResearch, 715-166-150) for 2 h at room temperature. Sections were washed and mounted using VECTASHILD antifade mounting medium with DAPI. Images were obtained using Zeiss Axio Observer.Z1 microscope (Carl Zeiss Microscopy).

### Transmission electron microscopy

Islets in suspension were pelleted in 2% low melting point agarose and subsequently fixed in 2.5% glutaraldehyde with 2% paraformaldehyde in 0.15M cacodylate buffer containing 2mM calcium chloride, pH 7.4, for one hour at 4°C. The pellet was trimmed down to contain the minimal amount of agarose possible, washed in buffer, and secondarily fixed in 1% osmium tetroxide/0.3% potassium ferrocyanide in buffer. Subsequently, the pellet was washed in water and stained with 2% uranyl acetate followed by a graded dehydration in ethanol (35%, 50%, 70%, 90%, 100%, 100%, 100%). Samples were then rapidly infiltrated in Spurr’s resin using a Pelco BioWave microwave processing unit (Ted Pella, Redding, CA), embedded in Pelco Pyramid tip mold (Ted Pella, Redding, CA), and cured at 60°C overnight. 70nm ultrathin sections were then cut on a Leica UC7 ultramicrotome (Leica, Vienna) and Islets were examined on a Libra120 (Zeiss, Oberkochen, Germany) at 120V. Transmission electron microscopy was performed by the Mayo Clinic Electron Microscopy Core.

### Metabolic studies

For glucose tolerance test (GTT), fasted mice (12h) were intraperitoneally injected with glucose solution at the dose of 1 g/kg body weight. Plasma glucose levels were measured in the blood samples from the tail vein at 0 minutes, 15 minutes, 30 minutes, 60 minutes, and 120 minutes after glucose injection by glucose meter. For *in vivo* insulin secretion, fasted mice (12h) were intraperitoneally injected with glucose solution at the dose of 1 g/kg body weight. Blood samples from the tail vein were collected at 0 minutes, 15 minutes, 30 minutes, 60 minutes after glucose injection. For first phase insulin secretion, blood samples from the tail vein were collected at 0 minutes, 5 minutes, 10 minutes, 15 minutes after glucose injection Serum insulin levels were measured by Mouse Ultrasensitive Insulin ELISA kit (ALPCO, Catalog 80-INSMSU-E10).

### *Ex vivo* Glucose stimulated insulin secretion (GSIS)

Mouse pancreatic islets were isolated as previously described^69^. Mouse islets were allowed to recover overnight from isolation. For cytokines mix-stressed islets, isolated islets were treated with IL-1β (1ng/ml), TNF-α (5 ng/ml), and IFN-ɤ (5 ng/ml) in the presence and absence of 1α,25-Dihydroxyvitamin D_3_ (10 nM, Sigma, D1530-10UG) for 24 hours before GSIS. Islets were then size matched and groups of 10 islets were incubated for 30 minutes at 37°C with CO_2_ in Krebs-Ringer bicarbonate HEPES (KRBH) buffer (130 mM NaCl, 5 mM KCl, 1.2 mM CaCl2, 1.2 mM MgCl2, 1.2 mM KH2PO4, 20 mM HEPES pH 7.4, 25 mM NaHCO3, and 0.1% BSA) containing 3 mM glucose, 20 mM glucose, and 20 mM glucose with 40 nM Exendin-4, respectively. Supernatant was collected, and islets were lysed overnight in acid-ethanol solution (1.5% HCl in 70% ethanol). Secreted insulin and islet insulin content were determined by Mouse Ultrasensitive Insulin ELISA kit (ALPCO, Catalog 80-INSMSU-E10), and normalized by the total islet insulin amount. Human islets were size matched and groups of 10 islets were incubated for 30 minutes at 37°C with CO_2_ in Krebs-Ringer bicarbonate HEPES (KRBH) buffer (130 mM NaCl, 5 mM KCl, 1.2 mM CaCl2, 1.2 mM MgCl2, 1.2 mM KH2PO4, 20 mM HEPES pH 7.4, 25 mM NaHCO3, and 0.1% BSA) containing 2.8 mM glucose, 16.7 mM glucose, and 16.7 mM glucose with 20 mM KCl, respectively. Supernatant was collected, and islets were lysed overnight in acid-ethanol solution (1.5% HCl in 70% ethanol). Secreted insulin and islet insulin content were determined by Human Insulin ELISA kit (ALPCO, Catalog 80-INSHU-E01.1), and normalized by the total islet insulin amount.

### RNA sequencing and analysis

Total RNA was isolated from isolated islets or cell pellets using the RNA mini kit (QIAGEN, 74104). RNA-Seq libraries prepared from two or three biological replicates for each experimental condition were sequenced on the Illumina HiSeq 2500 using bar-coded multiplexing and a 150bp read length. Reads were mapped to mm10 mouse reference sequence or GRCh38 rat reference sequence using STAR (v2.7.11b). Differential gene expression analysis, statistical testing and annotation were performed using DESeq2 (v1.30.1). RNA-Seq results for genes of interest were explored visually using the WashU Epigenome Browser (v59.2.1). Gene ontology analysis was generated using Metascape.

### Quantitative PCR (qPCR)

Total RNA was isolated from isolated islets using the RNA mini kit (QIAGEN, 74104). Reverse transcription was performed with AzuraFle cDNA Synthesis Kit (Azura, AZ-1998). Real time quantitative PCR with reverse transcription (RT-qPCR) was performed using Forget-Me-Not EvaGreen qPCR Master Mix (Biotium, 31041) with a thermal cycle of 95°C for 10 min, followed by 45 cycles of 95°C, 20s; 60°C, 20 s; 72°C, 20s, plus a melting step (95°C, 30s; 68°C, 60s; ramp at 0.05°C /s and 98°C, 15s). Relative quantification of gene expression was analyzed with the ΔΔCt method. Data was normalized to the levels of the internal control *Gapdh* and showed as the mean with SEM error bars. Statistical comparisons were made using Student’s t-test. Primer information is provided in Oligonucleotides table.

### ATAC-seq and analysis

50,000 fresh Sirt7WT or Sirt7KO INS1 cells were collected and washed with ice-cold PBS. Cells were lysed in cold lysis buffer (10 mM Tris-HCl, pH 7.4, 10 mM NaCl, 3 mM MgCl_2_, 0.1% Tween-20, 0.01% Digitonin, and 0.1% NP4-). The nuclear pellets were washed with wash buffer (10 mM Tris-HCl, pH 7.4, 10 mM NaCl, 3 mM MgCl_2_, and 0.1% Tween-20). The nuclear pellets were then subjected to the transposition reaction using the Nextera DNA Library Prep Kit (Illumina, FC-121-1030) for 30 min at 37°C. Prepared libraries were purified using MinElute PCR Purification Kit (Qiagen, 28204) and amplified via PCR. The optimal number of amplification cycles was determined by qPCR to avoid over-amplification. The final libraries were purified using AMPure XP beads (Beckman, A63882) and sequenced on Illumina NovaSeq 6000 with 150-bp paired-end reads. Reads were aligned by Bowtie2 (v2.4.2) to rn4 and peaks were called by Homer using default settings. Non-unique mappings, mitochondrial reads, and PCR duplicates were removed using SAMtools (v1.12). Accessible regions (peaks) were called using MACS2 (v2.2.7) with a q-value cutoff of 0.05. For differential accessibility analysis, we used DESeq2 (v1.30.1) to identify significantly altered peaks (defined by |log_2 FC| > 1 and FDR < 0.05). Transcription factor motif enrichment analysis was performed by HOMER (v4.10) using default settings (Fold change > 4, p value < 0.0001).

### CUT&RUN

5×10^5^ fresh cells were analyzed using CUT&RUN using anti-H3K18Ac (CST, 13998S). Prepared libraries were purified using MinElute PCR Purification Kit (Qiagen, 28204). Paired-end Illumina sequencing libraries were prepared from CUT&RUN-enriched DNA using the NEBNext Ultra II DNA Library Prep Kit (NEB, E7103) and sequenced on the Illumina NovaSeq 6000 with 150-bp paired-end reads.

### Immunoprecipitation

For Co-Immunoprecipitation (Co-IP), cells are lysed using ice-cold lysis buffer (20mM HEPES, 0.2mM EDTA, 0.3 mM NaCl, 0.5% NP40, 15% glycerol) for 30 min, and the supernatant was collected after centrifuge. Immunoprecipitations were performed using V5-magnetic beads (CST 53475) overnight at 4C. Collected beads were washed with lysis buffer twice. Beads were then resuspended in 1x sample buffer (Pierce, 84788) for blotting. For mass-spec samples, V5-tagged proteins were purified as described above, and washed 3 times in ice-cold PBS.

### Western blotting

MIN6 cells seeded in 6-well plate were washed with ice-cold PBS and lysed using ice-cold RIPA buffer (Sigma, R0278) with protease inhibitor (Sigma, 11836145001). Quantification was performed using BCA protein assay kit (Pierce, 23225). Lysates were mixed with sample loading buffer and denatured at 95°C for 10 min. Samples were analyzed with SDS-PAGE on 4-20% Mini-PROTEAN TGX precast protein gels (Bio-Rad, 456-1033) with equal amount of protein loading. Samples were transferred into a PVDF membrane and membrane blocking was performed using 5% nonfat dry milk. Primary antibodies were incubated overnight at 4◦C: anti-SIRT7 (Proteintech, 12994-1-AP), anti-VDR (CST, 12550S), anti-H3K18Ac (CST, 13998), anti-H3K14Ac (CST, 7627) or anti-alpha Tubulin (Proteintech, 66031-1-Ig) primary antibodies Secondary antibodies were incubated for 2 h at room temperature: anti-rabbit IgG HRP-linked (CST, 7074) and anti-mouse IgG HRP-linked (CST, 7076). HRP was detected using West Pico PLUS Chemiluminescent Substrate (ThermoFisher, 34578).

### Mass spectrometry

Mass spectrometry was performed by Mass Spectrometry Core of Mayo Clinic. The V5 tagged proteins were eluted beads with 5% acetic acid, neutralized with Tris pH 8.2 buffer and lyophilized. The proteins were reduced with 2mM TCEP (Sigma-Aldrich)/20mMTris pH 8.2/0.002% Zwittergent 3-16 at 90°C for 5minutes, then alkylated with 2mM iodoacetamide (Thermo Scientific) at room temperature, in the dark for 15 minutes, followed by digestion with 0.2ug trypsin/LysC enzyme mix (Promega), incubating overnight at 37°C. The digest mixture was acidified and analyzed by nanoLC-tandem mass spectrometry with an ThermoScientific Orbtrap Exploris 480 mass spectrometer coupled to a Vanquish Neo nano-LC system. The peptides were loaded onto a Pep Map C18 trap (300um x 5mm) (Thermo) and peptides separated with an IonOpticks Ulimate TS C18,75um x 25cm column with solvent A (2% ACN, 0.2% formic acid, in water) and solvent B (80% ACN, 10% IPA, 0.2% formic acid, in water) with a flow rate of 300ηl/minute running a gradient of 3-35% B over 120 minutes at curve 6, 35-90% B over 10 minutes and hold at 90% B for 5 minutes. The mass spectrometry data was acquired in data dependent acquisition mode with a 3 second cycle time. The MS1 survey scan range was 340-1800 m/z with a resolution of 120,000 (@200m/z) with the automatic gain control (AGC) set to 2×10^6^ ions (200%) and the ion inject time set to 50ms. Precursor ions in the scan range of 340-1600 m/z, with positive charge states from 2-5, were sequentially selected with an isolation window of 1.2 m/z and fragmented with high energy collisional dissociation (HCD) with an NCE setting of 28% and scanned at resolution 15,000 with the AGC setting at 100% (1×10^5^ ions) and the ion inject time set to 30ms. The dynamic exclusion feature was used to prevent any ion within a 14ppm window of the selected ion, from being chosen again for MS/MS fragmentation for at least 40 seconds. The raw data was processed with MaxQuant (2.0.3.0) using Andromeda search engine against the Swissprot rat database (UniProt.com; ver. 2024_01) that also contained the V5-SIRT7 fusion sequence. The search parameters were full trypsin specificity with carbamidomethyl cysteine as a fixed modification and oxidized methionine and protein N-terminal acetylation as variable mods. Protein and peptide identifications were filtered at a 1% false discovery rate. We acknowledge the assistance of the Mayo Clinic Proteomics Core, a shared resource of the Mayo Clinic Cancer Center (NCI P30 CA15083).

## Statistics

Statistical analyses were performed using GraphPad Prism 8.0.2. The results were expressed as means ± SEM. The number of biological replicates, sample sizes, and statistical tests used are specified in the figure legends. For comparisons between two groups, statistical significance was assessed using two-tailed unpaired Student’s t-tests. For experiments involving multiple groups, one-way ANOVA was applied as appropriate, followed by Tukey’s or Sidak’s multiple-comparison post hoc tests. For experiments involving repeated measurements over time, two-way repeated-measures ANOVA was used. For *in vivo* metabolic phenotyping (including fasting glucose, IPGTT, and insulin secretion assays), area under the curve (AUC) was calculated using GraphPad Prism and compared between groups using the statistical tests described above. Values with p < 0.05 were considered statistically significant.

## Acknowledgments

This work was supported by NIH (R01 DK132651 and R01DK143607 to Z.W. and A.M., K01 DK120808 and UL1 TR002377 to Z.W.). Z.W was also supported by Roubos Family Fund in Research and the Mayo NORP program. L.W. was supported by HIRN Data Scholar Award and IIDP DRTSA.

---

**Figure S1.**
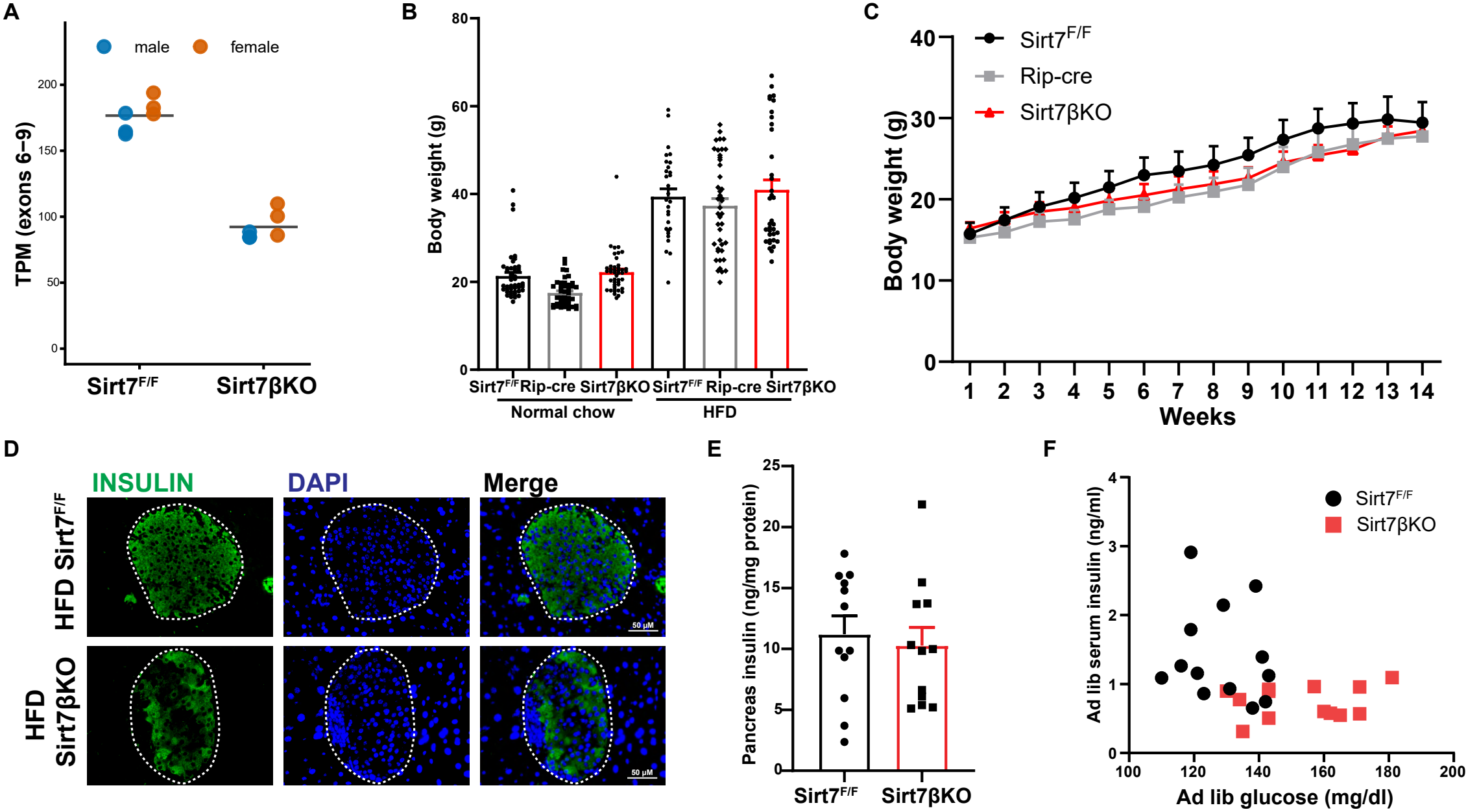
Loss of SIRT7 do not influence β cell mass but disrupt impaired glucose homeostasis. **A.** Transcripts per million (TPM) of targeted deletion region (Exons 6-9) of Sirt7 in islets from male and female mouse model. **B.** Weight of Sirt7^F/F^, Rip-cre, and Sirt7βKO mice fed with normal chow or HFD (n = 29-41 animals/group). **C.** Weekly body weight of Sirt7^F/F^, Rip-cre, and Sirt7βKO mice fed with HFD through 14 weeks (n = 6-8 animals/group). **D**. Representative images of immunofluorescence staining of INSULIN (green) and DAPI (blue) in pancreas from female Sirt7^F/F^ and Sirt7βKO mice fed with HFD for 16 weeks. Scale bar, 50 µm. **E.** Pancreatic insulin content in lean Sirt7^F/F^ or Sirt7βKO mice (n = 12 animals/group). **F.** Plot of *ad lib* serum insulin and blood glucose in individual lean Sirt7^F/F^ and Sirt7βKO mice at 8 weeks of age (n = 12-13 animals/group). All data are represented as mean ± SEM, with statistical analysis performed by one-way ANOVA.

**Figure S2.**
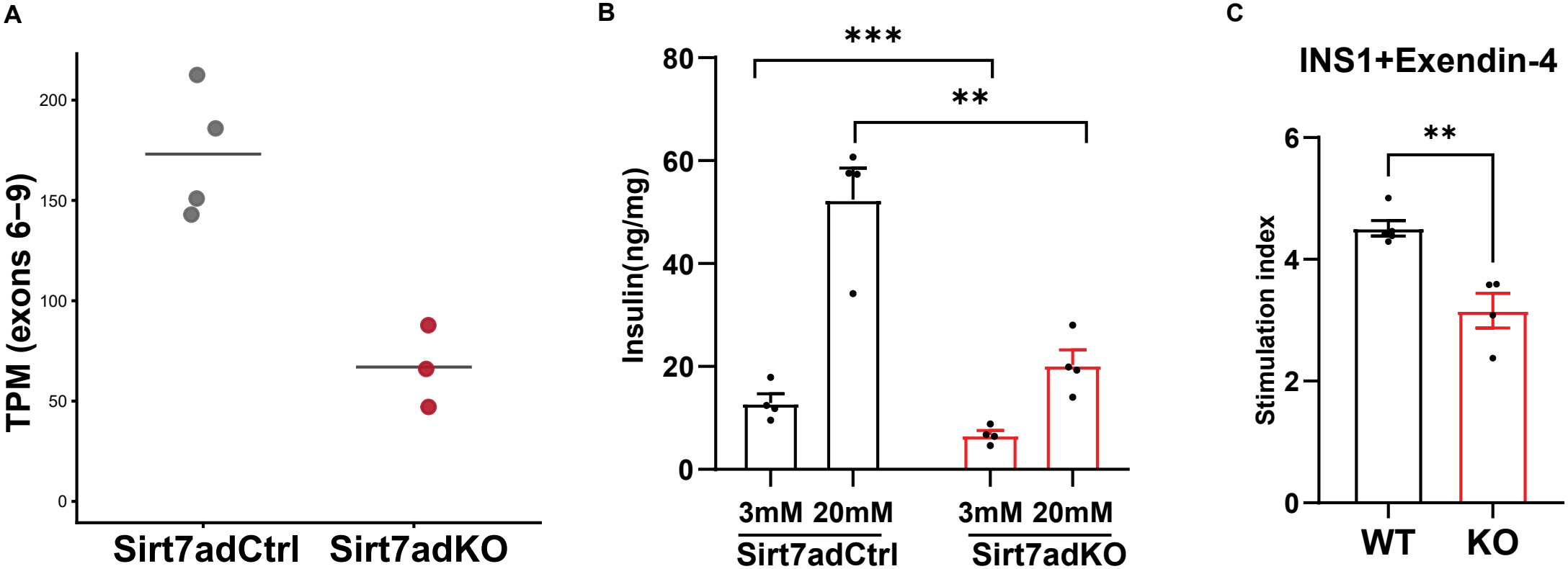
SIRT7 is essential for β cell insulin secretion. **A.** Transcripts per million (TPM) of targeted deletion region (Exons 6-9) of Sirt7 in adenovirus-transducted islets. **B**.Insulin secretion of Sirt7adCtrl and Sirt7adKO islets at 3 mM and 20 mM glucose (n=4 biological replicates). **C.** Stimulation index of Sirt7F/F and Sirt7KO INS1 cells stimulated with Exendin-4 (n=5 biological replicates). All data are represented as mean ± SEM, with statistical analysis performed by Student’s t test (C), or one-way ANOVA (B) (***p < 0.001, **p < 0.01).

**Figure S3.**
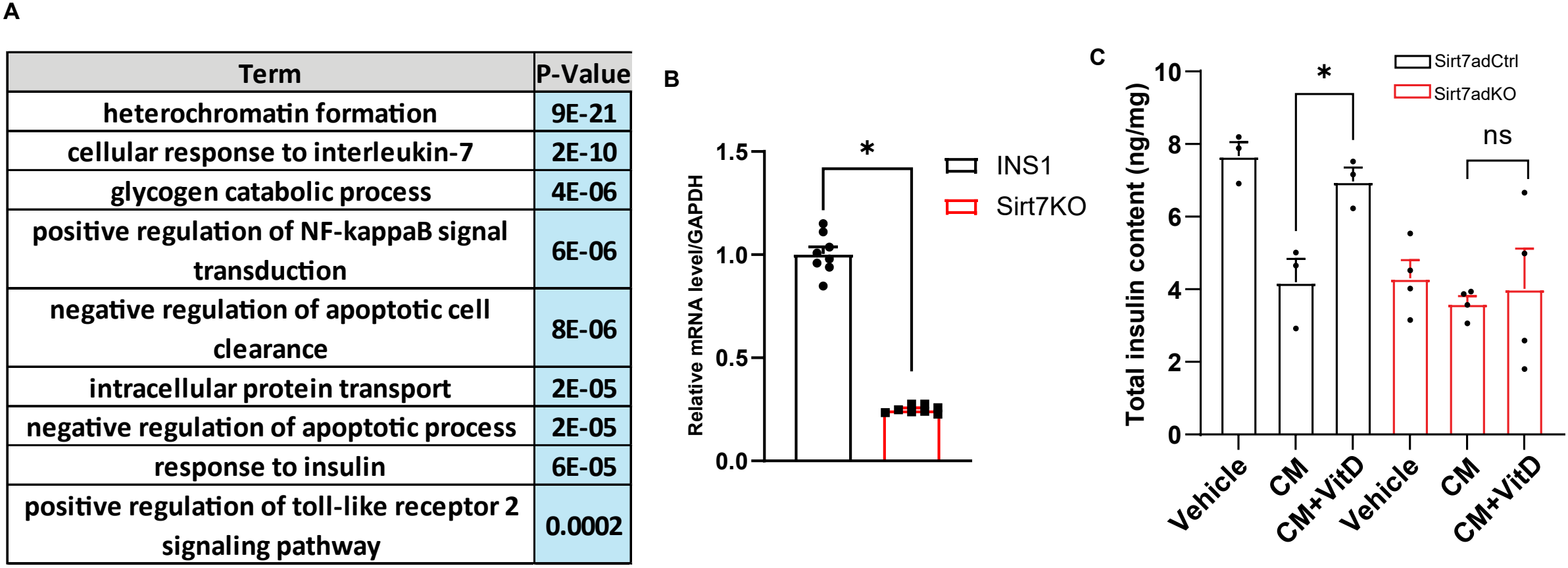
SIRT7 protects β cells against inflammation. **A.** Enriched GO terms of SIRT7 interactome. **B.** qPCR targeting the deleted exon of Sirt7 in INS1 and Sirt7KO INS1 cells showing the knockout efficiency (n = 8 samples/group). **C**.Total insulin content of IFN-ɤ (2ng/ml)+ IL-1β (10ng/ml)-stressed islets, treated with or without vitamin D (n=4 biological replicates). All data are represented as mean ± SEM, with statistical analysis performed by one-way ANOVA (B, D) (*p < 0.05).

**Figure S4.**
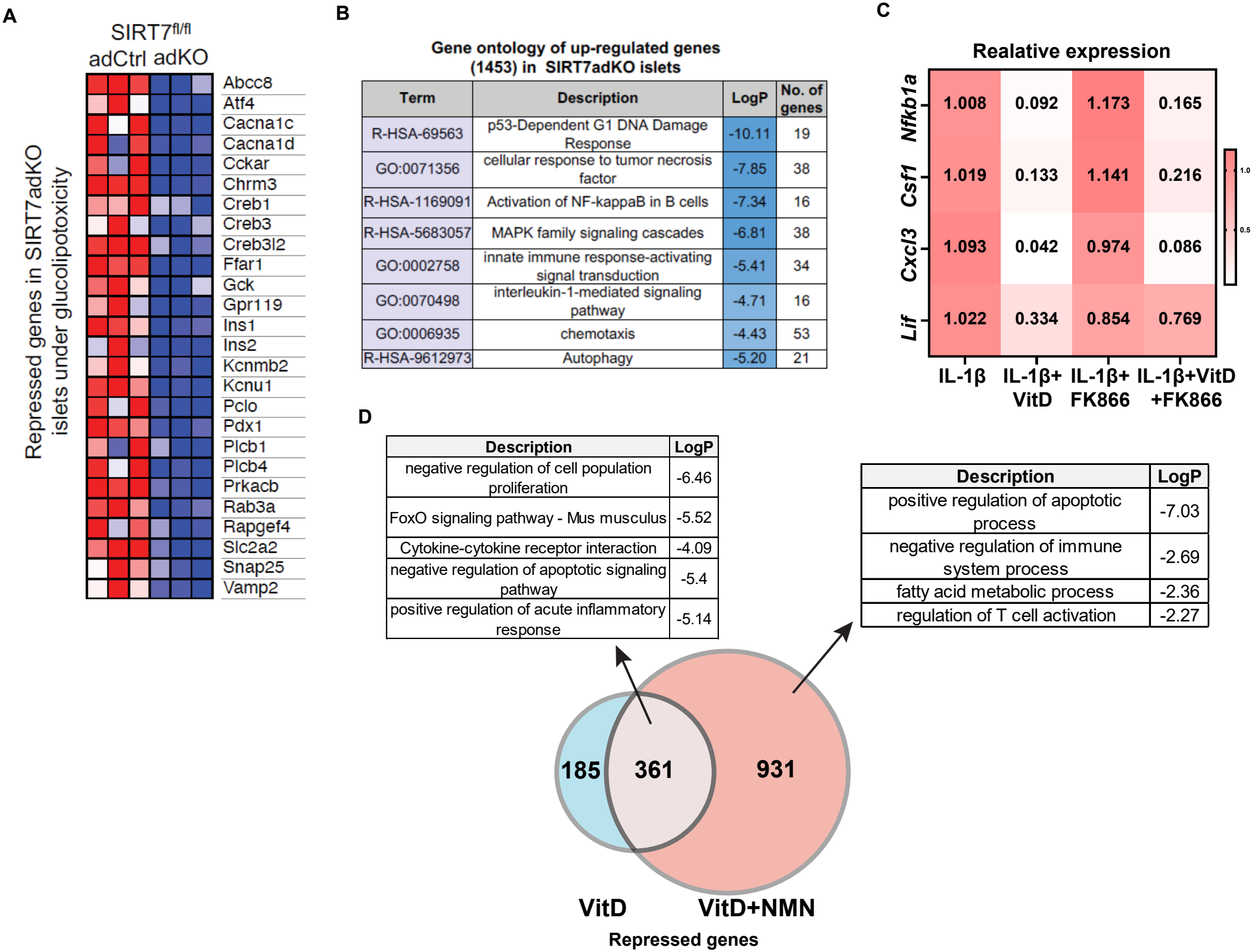
Loss of SIRT7 increases islet susceptibility to glucolipotoxicity *in vitro*. **A.** Heatmap of expression of insulin secretion pathway genes that are significantly reduced in SIRT7adKO islets, stressed with palmitic acid-BSA (0.2mM/ml) and 20 mM glucose. **B.** GO analysis showing multiple inflammation related pathways are enriched in the group of genes repressed by SIRT7 under metabolic stress. **C**. Heatmap of relative expression of VDR-suppressed targets genes from INS1 cells treated with IL-1β or IL-1β+FK866. **D**. Venn diagram (bottom) and GO analysis (top) showing shared repressed targets by VitD or VitD+NMN. All data are analyzed by DESeq2 with Benjamini-Hochberg adjustment for multiple testing (FDR < 0.05)

**Figure S5.**
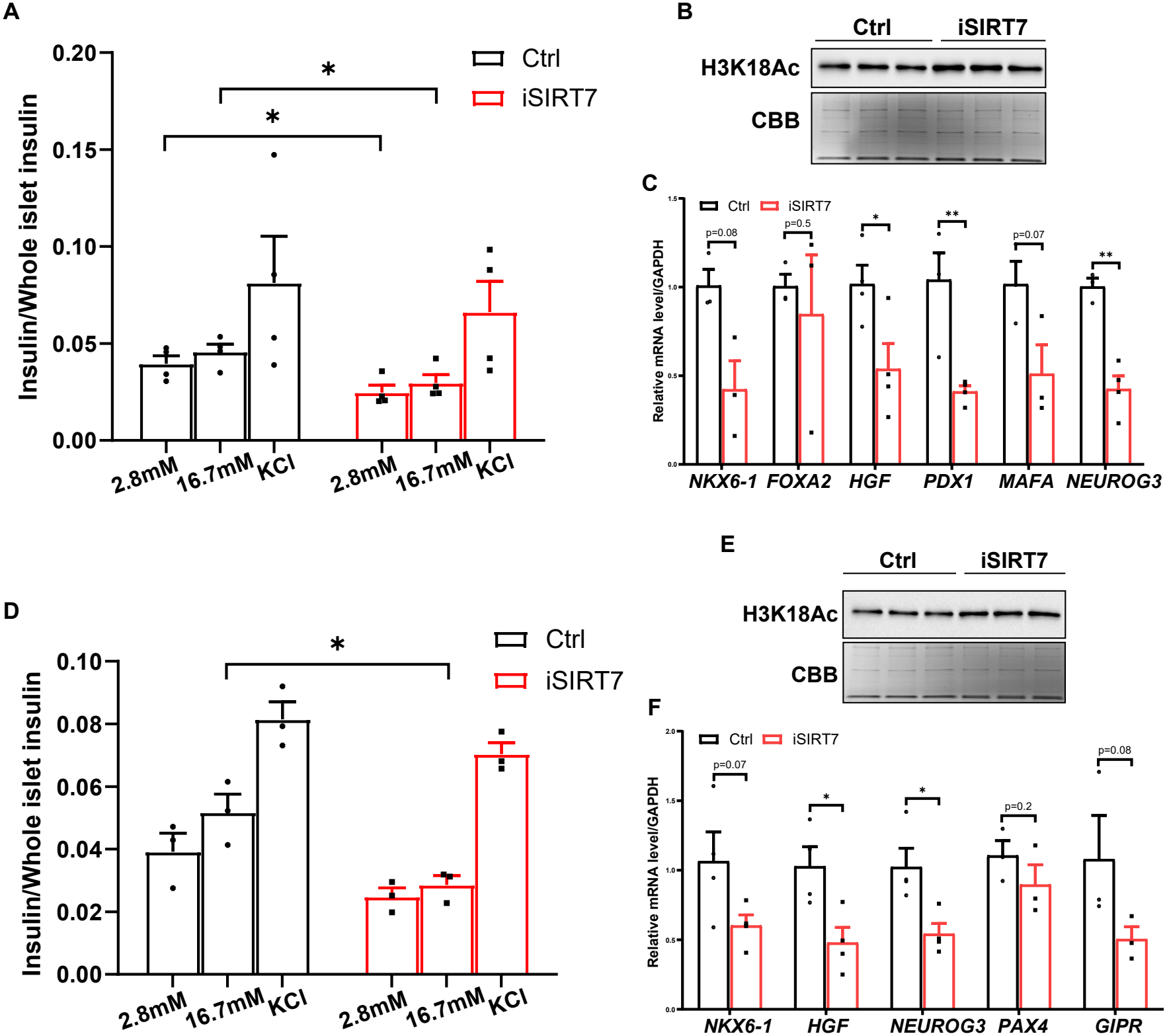
Inhibition of SIRT7 impaires β cell function in human islets. **A.** *Ex vivo* GSIS at 2.8 mM, 16.7 mM glucose and 16.7 mM glucose+KCl of human islets (human subject 2, n= 3 replicates). **B**. Western blot of H3K18Ac in human islets treated with vehicle or SIRT7 inhibitor normalized with coomassie blue staining (human subject 2, n= 3 replicates). **C**. qPCR showing representative genes in human islets treated with vehicle or SIRT7 inhibitor (human subject 3, n= 3 replicates). **D.** *Ex vivo* GSIS at 2.8 mM, 16.7 mM glucose and 16.7 mM glucose+KCl of human islets (human subject 3, n= 3-4 replicates). **E**. Western blot of H3K18Ac in human islets treated with vehicle or SIRT7 inhibitor normalized with coomassie blue staining (human subject 3, n= 3 replicates). **F**. qPCR showing representative genes in human islets treated with vehicle or SIRT7 inhibitor (human subject 2, n= 3 replicates). All data are represented as mean ± SEM, with statistical analysis performed by Student’s t test (C, F), or one-way ANOVA (A, D) (**p < 0.01, *p < 0.05).

